# Studyflow: an executable visual notation for designing, running, and reporting experimental studies

**DOI:** 10.64898/2026.12.08.772174

**Authors:** Morteza Ansarinia, Hoorieh Afkari, Pedro Cardoso-Leite

**Affiliations:** University of Luxembourg, Luxembourg

**Keywords:** scientific workflows, process modeling, BPMN, reproducibility

## Abstract

Experimental studies in cognitive sciences are hard to replicate, verify, and understand. One cause of these difficulties is that a study’s processes are scattered across protocols, code, data, and figures that are neither machine-readable nor mutually consistent. To bring these processes together, we present *Studyflow*. It is a visual notation that describes an entire study, in the vocabulary of experimental design, as one diagram humans can understand and computers can execute. Built on BPMN, an established process-modeling standard, the diagram is at once the study’s protocol, runnable implementation, data model, analysis plan, provenance record, and publication figure. The documents a study requires, such as the participant flow and checklists, are generated from the Studyflow diagram, ensuring consistency across documents by design. Studyflow tracks every change to a study and records what happened and when. A study can be validated and simulated before data collection, rerun from the same file, and compared with its registered version to expose any deviation. We demonstrate Studyflow on a complete study with artificial agents and release open source tools to create, validate, and run diagrams. Studyflow thus lays the foundation for a new generation of research tools that make studies transparent, verifiable, and replicable for human and AI stakeholders alike.

**Impact statement:** A single human-understandable, machine-readable diagram serves as a study’s protocol, experiment orchestration script, data model, analysis plan, data provenance, and publication figure.

## Introduction

An experimental study, in cognitive science as in other disciplines, passes through many hands and computerized systems. It is designed, evaluated, approved, preregistered, run, analyzed, reported, reviewed as a manuscript, used as training data, and rebuilt by a replicator. Each stage typically creates its own artifacts (e.g., data, diagrams, text files, code). Critically, there are no robust mechanisms to ensure that those artifacts remain consistent. Because each artifact carries its own copy of the study’s parameters (with different copies typically containing overlapping subsets of information), there is a substantial risk that copies drift apart and information about the study becomes ambiguous, inaccurate, or plainly wrong. Such drift has been documented at several stages of a study’s lifecycle, from design through reporting. For instance, only nine of 67 audited studies reported their outcomes faithfully (***Goldacre et al., 2019***), and only 11 of 35 open-data articles could be reproduced without author assistance (***Hardwicke et al., 2018***, see Appendix 1 for a review).

One key reason for these consistency failures is the lack of standardized processes. Over the past decade, there have been notable efforts toward standardizing data, i.e., how data are formatted, organized in files, named, and shared (see, e.g., ***Gorgolewski et al., 2016***; ***Rübel et al., 2022***; ***Psych-DS Working Group, 2024***; ***Behaverse Project, 2025***), an objective that undoubtedly remains essential. However, standardized data alone are insufficient to close the reproducibility gap. We also need *standardized processes* that cover the entire research pipeline (***Aguilar et al., 2022***; ***Momeni et al., 2026***).

Processes are harder to standardize than data because experimental studies can be complex, involve many actors, stakeholders, and tools, and serve a variety of purposes. These processes are currently handled in idiosyncratic, fragmented ways. They may be described in prose or handmade diagrams and scattered across project documents, lab handbooks, slides, or custom code (***Open Science Collaboration, 2015***; ***Nosek et al., 2022***). Despite initiatives to promote greater standardization of processes (typically through voluntary narrative reporting, preregistration, or data sharing), adoption of these practices remains limited (***Hardwicke et al., 2024***). Furthermore, when standards are based only on narrative reporting, checking a study against them requires substantial human effort and is subjective and error-prone.

Finally, current practices are not flexible enough to handle the dynamic nature of studies. A preregistration, for example, fixes a static plan before a study starts but cannot always track the gap between that plan and what actually happened during its execution (***Claesen et al., 2021***; ***Hardwicke and Wagenmakers, 2023***). The Methods section of a publication does not fully record what happened either (***Carp, 2012***; ***Errington et al., 2021***).

The problem with current practices is partly motivational, since the added effort of adopting and applying those practices may not yield immediate benefits. However, simply convincing more people to endorse current standards will not suffice. The root problem is structural, and addressing it requires standardizing research *processes*.

This structural problem lies in how research processes are currently written down, in prose and in custom code. There are fundamental reasons why this combination cannot keep a study’s artifacts consistent. A software program does two things (***Gelernter and Carriero, 1992***). It computes (shows a stimulus, scores a response, fits a model), and it coordinates those computations into a whole (their order, the conditions that decide which one runs next, and the data each provides or consumes). Experimental studies may share the code that computes but typically leave the coordination implicit, spread across function calls and shared variables. This implicit coordination is exactly where information drift accumulates. A workflow notation makes the coordination explicit, in a form people can easily understand and verify. Moreover, both prose and code have key limitations. Prose is accessible to most humans but is subject to interpretation. For example, the same question given to many analysts returns many distinct analyses (***Silberzahn et al., 2018***; ***Botvinik-Nezer et al., 2020***), and a language model can read the same protocol differently from one context to the next (***Sclar et al., 2024***). Code, on the other hand, is unambiguous but substantially limits the number of people who can understand the study. Fortunately, this is a common problem with a known solution, namely a coordination language that is both readable and unambiguous.

The solution we propose to overcome the challenges listed above rests on several key insights. There must be a single artifact that holds both the process and the data models, and is used across every stage of the research by all the stakeholders involved. Reproducibility must be a core property of that self-contained artifact, rather than optional documentation that lives beside it. Addressing the various use cases described above led us to a small set of design principles for such an artifact (Appendix 1—table 1). Appendix 1 reviews current approaches, including workflow engines, experiment builders, reporting guidelines, data standards, and visual notations. Studyflow, the solution we present here, is a visual notation that gives the experimental process a single representation that is machine-readable, human-understandable, and executable. One diagram serves at once as the protocol, the runnable study, the data model, the analysis specification, the provenance (i.e., the record of what was done), and the publication figure. Each of these is the same artifact seen by a different audience, rather than a distinct artifact (Figure 1). In other words, Studyflow is a visual coordination language for experimental studies, written for both domain experts and technical experts. The computations stay in the tools built for them, while a Studyflow diagram carries the order of steps, the decisions, and the data dependencies that currently live in preregistrations, manuscripts, slides, data registries, and ad hoc scripts.

**Figure 1.**
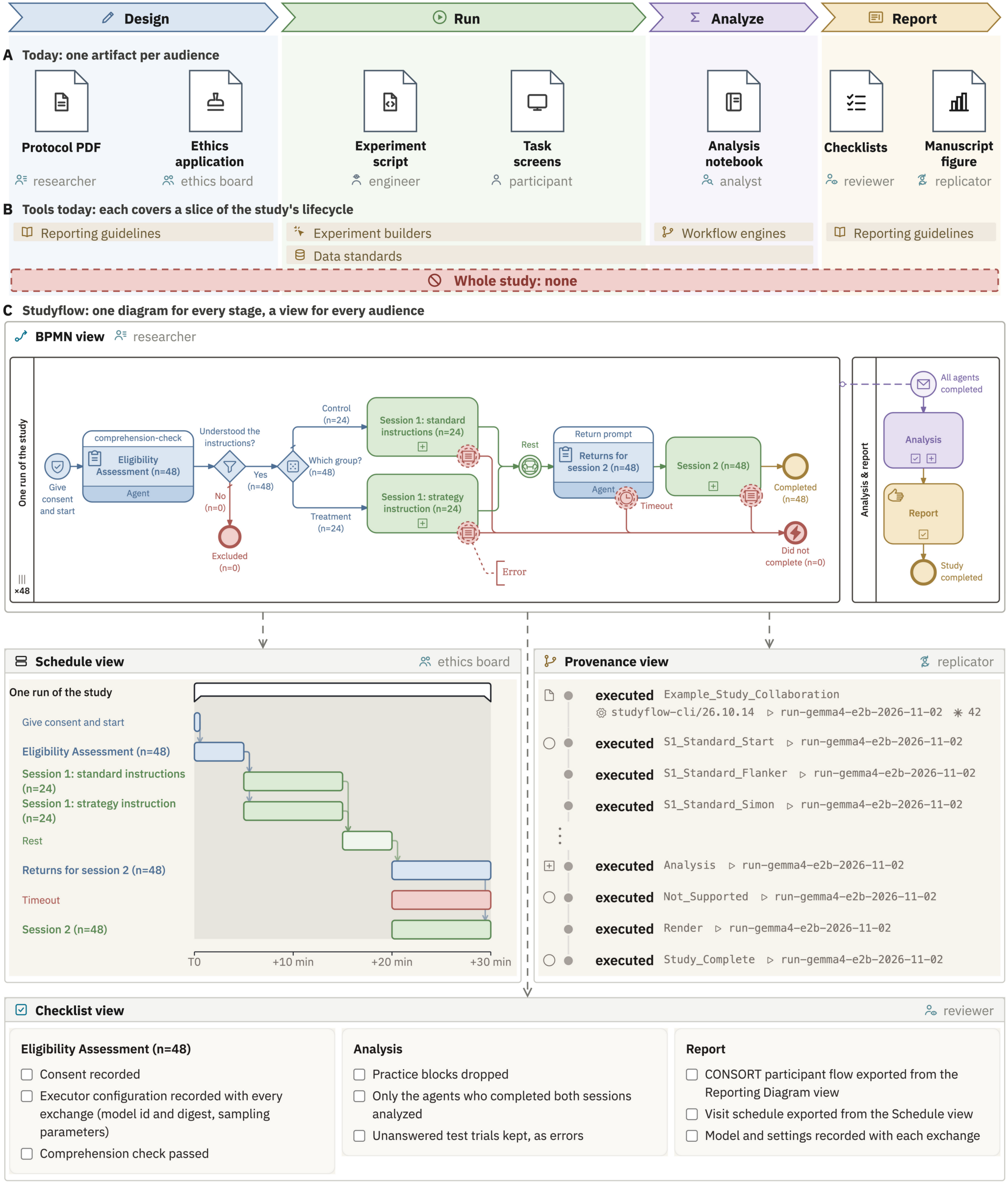
One diagram in place of many artifacts. (A) Current practice, with many artifacts across the four stages of a study’s lifecycle (Design, Run, Analyze, Report), information repeated across them, and each stakeholder using a different artifact. (B) Families of tools and the stages each covers. (C) The Studyflow approach, with an example study as one diagram that spans all four stages (shown in full in Figure 2), and three of the views generated from it (Schedule, Provenance, Checklist).

**Table 1.** Reading a Studyflow diagram. The table shows a selection of graphical elements, grouped by kind. The documentation of each release lists every element type (*Studyflow, 2026*).

| Graphical element | Name | Description |
|---|---|---|
|  | **Events** | A start event is where a process begins (e.g., recruitment of participants), and an end event marks where it exits. A timer event holds the process for a set time, such as the delay between two sessions. A rest, a Studyflow type, is a timed break or resting-state period. |
|  | **Tasks and subprocess** | An activity that a person, a software tool, or a computational agent performs. The plain task is the BPMN task, and the icons mark three Studyflow types (a cognitive task, a questionnaire, and an instruction). A subprocess embeds a flow of its own, such as a complex analysis, and its + marker shows it is drawn collapsed. |
|  | **Choreography task** | An exchange between two parties, such as task software sending a trial and an agent responding to it. Its bands name the parties, and the shaded band is the party that responds. |
|  | **Boundary event** | A rule or a timer on a task’s border (black) that can take a process off the main path, such as an exit rule, a deadline, or the handling of a software error. |
|  | **Gateways** | A decision on which path to take. The first is the BPMN gateway, and the other two are Studyflow gateways (a random allocation and an eligibility screen). |
|  | **Control flow and data flow** | Control flow (solid edges) says what happens next after a task completes. Data flow (dotted edges) says which data an activity reads or writes. Both kinds of flow are drawn in the same diagram. |
|  | **Pool and lane** | A pool visually separates the various parties involved in a study (e.g., participants, experimenter, external systems). Its lanes (black) separate the phases or subsystems of its process (e.g., the CONSORT phases of a trial, such as enrollment and allocation). |
|  | **Actor pools** | An actor pool, a Studyflow type, is a party that takes part in the study, such as a person, a software tool, a language model, or a robot. |
|  | **Message flow** | Message flow (dashed edges) is the information that passes between pools, such as a trial sent to an agent and the response that comes back. |
|  | **Data objects** | Data the study reads or records while it runs. Studyflow extends the basic BPMN data object with several specific data types and corresponding schemas (e.g., a prompt for a language model, an EEG recording with its event markers). |
|  | **Datasets** | Data persisted and kept after the study completes. Studyflow extends the basic BPMN data store with several types for a dataset in a community format (e.g., a BIDS dataset for brain imaging data, a Psych-DS dataset for psychological data, a Behaverse Data Model dataset for behavioral data). |

The design of Studyflow follows from the realization that the problem at hand meets the classic criteria for preferring a domain-specific language (i.e., a notation built around one field’s recurring structures, ***Mernik et al., 2005***) over general-purpose languages and tools (e.g., Python, workflow engines). However, rather than inventing a new language from scratch, Studyflow extends a tried-and-tested notation that many engineers and researchers already recognize, the Business Process Model and Notation (BPMN 2.0; Appendix 2—table 1 defines this and the other technical terms used in the paper). BPMN is an expressive and well-documented standard for visually describing complex processes (***Object Management Group, 2014***; ***White, 2004***). It is widely adopted (***Geiger et al., 2016***) and has been extended and applied in research and clinical settings (***Braun et al., 2014***; ***Dhond et al., 2021***; ***Knight et al., 2024***; ***Pufahl et al., 2022***; ***Zarour et al., 2019***).

This paper makes three key contributions. The first is the Studyflow *notation*, which is a domain-specific BPMN 2.0 profile (i.e., an extension that adds element types without changing the standard) that carries the elements experimental research needs. The notation is defined by a set of schemas and supported by open source tools released under the MIT license. It makes BPMN accessible to researchers who run experiments, in cognitive science and beyond, by presenting it in the language of experimental design. The second contribution of this work is a formal account of the Studyflow *diagram* that precisely defines what a diagram contains, when it is well-formed, how each view is derived from it, and how it runs (Materials and methods). Finally, the third contribution is a demonstration of Studyflow’s capabilities. We test whether multiple undisclosed changes to a preregistered study are detected, and we run an example study end to end from one diagram. In that example study, cohorts of artificial participants follow the protocol of a CONSORT-style randomized trial. They are enrolled, screened, allocated to experimental groups, administered a Flanker and a Simon task in two separate sessions, excluded if they meet certain criteria, analyzed, and reported on, all through that single Studyflow diagram. We used artificial agents as participants in this demonstration for convenience; the same protocol could be administered to human cohorts through the same interface. Together, these contributions demonstrate that a single Studyflow diagram can support the complete study lifecycle in a way that is robust, efficient, reproducible, transparent, and auditable.

## The Studyflow notation

This section introduces the Studyflow notation. It first presents the graphical elements a diagram is drawn with and how they relate to the BPMN standard. It then describes what a diagram states about a study, how views present that information to different audiences, and how a diagram is executed. Figure 2 shows these elements in the example study, which the Results section follows stage by stage, and Materials and methods gives the full specification.

**Figure 2.**
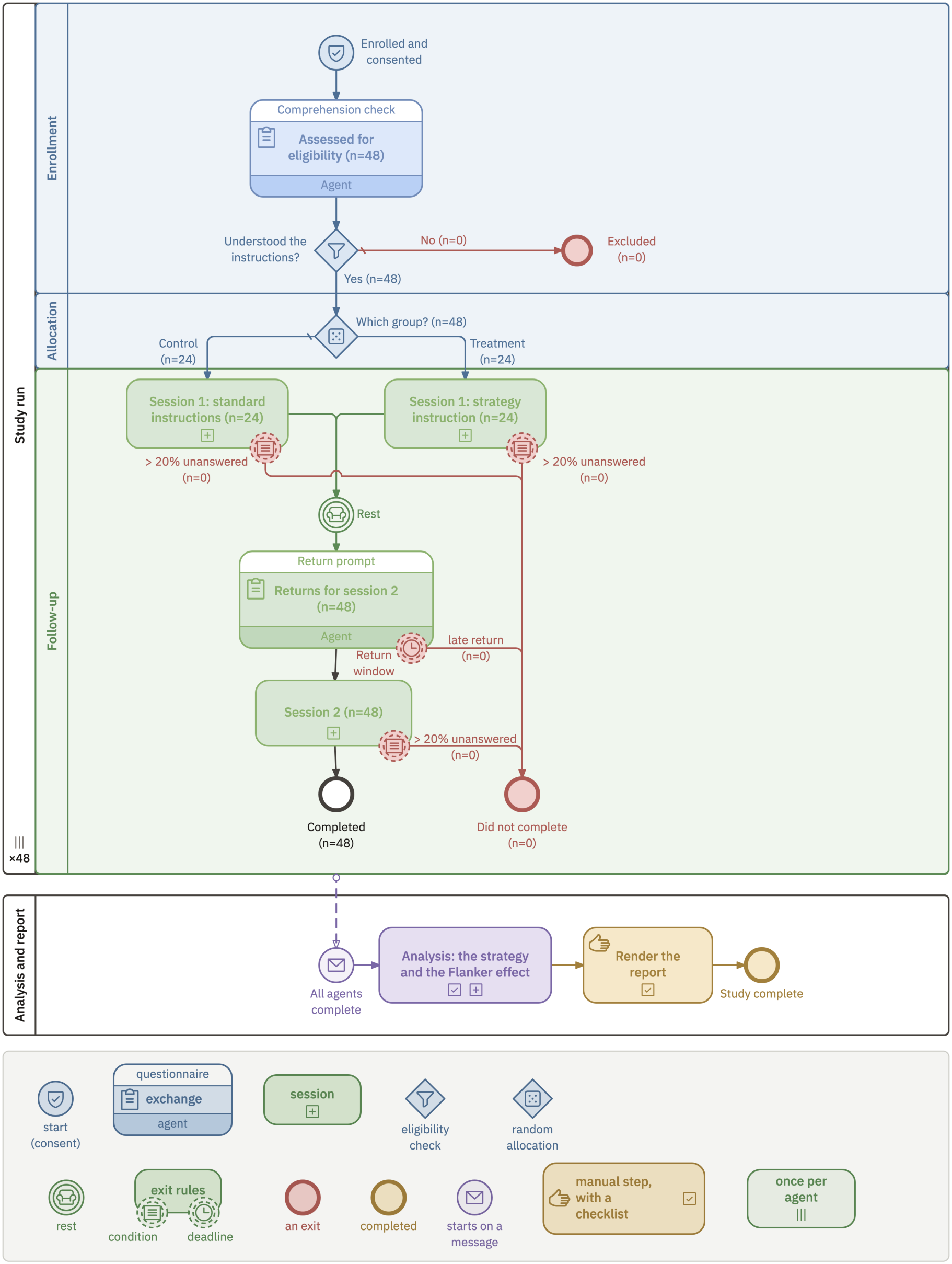
The example study after it was run, shown as a Studyflow diagram. The counts (n) are those of the run with Gemma 4 E2B. The upper pool (“Study run”) is executed once per agent, and its lanes follow the CONSORT phases. At the allocation gateway, each agent is assigned to one of the two groups; the paths of the two groups merge again at the rest that precedes session 2. In each choreography task (a box with one band at the top and one at the bottom, e.g., the assessment for eligibility), the lower band represents the agent. An agent can fail to complete the study, and each of these failure paths is labeled with its reason. The lower pool contains the analysis, which starts on a message (dashed arrow) that the upper pool sends once all agents have finished. Data flow is omitted here for simplicity but shown in Figure 3 and Figure 5. The box at the bottom is a key to the symbols.

Studyflow is a domain-specific profile of BPMN 2.0, the standard of the Object Management Group (OMG) for drawing processes (***Object Management Group, 2014***). It keeps BPMN’s graphical elements and their meaning, and it adds element types for experimental research through the extension mechanisms that the standard provides, without changing the standard (***Stroppi et al., 2011***). Table 1 shows a selection of these elements, grouped by kind. A Studyflow type keeps the shape of the BPMN element it extends and adds an icon (e.g., a random allocation is a BPMN gateway marked with a die). The description in each row of Table 1 says which elements are Studyflow types. Some of these types belong to the Studyflow core. Others come from extensions, each of which adds the element types and the code that executes them for one kind of data or equipment, such as EEG recordings or a social robot. A lab can add its own element types in the same way, through a schema that extends the core schema, and the extended diagram still exports to valid BPMN. The documentation of each release lists every declared element type (***Studyflow, 2026***), and Materials and methods (Execution) states where running a diagram departs from the BPMN specification.

### What a Studyflow diagram describes

#### Diagram

In the context of experimental research, the *nodes* of a diagram are a study’s events, tasks, gateways, and data. The *edges* record both what happens next after a task completes (control flow, i.e., the process dependencies) and which data each node reads and writes (data flow, i.e., the data dependencies). Unlike a classical BPMN process model, a Studyflow diagram also holds the study’s data model. It states the schema of each dataset (e.g., the names of the columns in a table) and the community format each dataset follows (e.g., BIDS format). Each element in a Studyflow diagram also has attributes for the values that running an experiment needs, such as the allocation ratio of a randomization gateway that distributes participants across experimental groups, or the settings of a task (e.g., the number of trials to be completed). Because each of these values has a place in the diagram, translating a textual description of a study into a Studyflow diagram reveals the values that the prose left unreported, which audits of published studies find to be common (see Appendix 1 for a review). The same elements describe the designs that experimental science commonly uses (Table 9). For example, a randomization gateway can allocate participants by simple randomization, in permuted blocks, within strata, or by minimization. Counterbalanced task orders are paths of a randomization gateway, and a delay between sessions is a timer event. Designs beyond these elements are handled in two ways. First, complex procedures, such as adaptive staircases, can be delegated to the external software that a task names. Second, extensions of the notation add elements for further kinds of data and equipment.

#### Views

Different audiences need different information about a study. For example, an ethics review panel wants a plan, while an analyst may want to understand where data came from and how. Studyflow meets these needs from one source by projecting the same diagram into several special-purpose views. A view selects the subset of information available in the Studyflow diagram that is relevant for one audience’s specific needs and displays that information in a familiar form, such as a schedule, a checklist, or a reporting diagram such as the CONSORT participant flow (Figure 1, panel C; Figure 6, panel B). The documents a study requires, such as the participant flow that a journal asks for, the schedule of visits that an ethics review panel reads, and the checklists of reporting guidelines, can therefore all be generated from the diagram.

A view is read-only. It shows only information that the diagram holds, and it never adds to or changes the diagram. In current practice, these documents are drawn by hand and can drift apart over the course of a study. In contrast, Studyflow views generated from the same diagram are consistent with it, and with each other, by construction.

#### Execution

A Studyflow diagram is not just an image; it contains structured information that can be consumed by different software programs. The validator, for example, can check whether the content of the diagram is complete and consistent. Most importantly, the runner program can orchestrate and execute the processes described in the Studyflow diagram. The runner presents each trial to an agent through one interface, so the same study can be taken by human participants in a web browser, by a language model, a vision model, or a decision model, by a robot, or by simulated agents, simply by swapping the actor pool (Listing 3). When a study is registered, the Studyflow diagram is a plan (prospective provenance). As the study runs, the Studyflow diagram accumulates a run record (retrospective provenance) of the environment in which it ran, the random seed, the state of every element, and what each activity read and wrote (***Moreau and Missier, 2013***). Any change outside the provenance history is a change to the plan itself (i.e., a deviation). The deviation report is thus the difference between the diagram’s two states, before and after execution, apart from the provenance history. It is computed automatically and can be inspected directly, whereas current practices require comparing and searching documents by hand. A run that is interrupted, for example when a participant closes the browser, can resume from its record, and the record can be exported in the W3C PROV standard and deposited with the data.

In summary, a Studyflow diagram is one object. People read it, machines validate and run it, each stakeholder gets the information they need about the study through specific views, and every run is recorded for traceability and completeness.

## Results: one study, from design to report

To demonstrate the capabilities of Studyflow, we follow one fictitious study from design to report. Importantly, this study is not intended to answer a scientific question about cognition, and its results say nothing about the models or about human cognition (***Lin, 2025***; ***Bean et al., 2025***). Its only purpose is to show how Studyflow works and how a study runs. Consequently, we chose a design that uses most kinds of elements in Table 1 and combines two task platforms, two sessions, and a registered analysis, which current tools usually handle separately.

### Study description

In this fictitious study, we used artificial agents as participants. Each agent completed the study once and responded to each trial through the same interface that human participants would use. Over two sessions, the agents completed two classic cognitive tasks twice, the Flanker task (***Eriksen and Eriksen, 1974***) in jsPsych and the Simon task (***Simon, 1969***) in the Behaverse assessment battery (***Behaverse, 2025***), each on its own platform. Artificial agents were randomly assigned to either a control or a treatment group. In the first session, all agents completed the Flanker task followed by the Simon task. In the Flanker task, both groups were told to respond with the direction of the middle arrow, whatever the direction of the arrows around it. The treatment group also received a strategy instruction that repeated this rule, asking the agents to look only at the middle arrow and not let the arrows around it change their answer. After a short rest, the second session started and all agents completed both tasks again, this time with the standard instructions only. Agents had to start the second session within a fixed time window. Agents who missed this window, or who left more than 20% of a task’s test trials unanswered, did not complete the study.

We ran three cohorts of 48 independent agents each, one cohort per model. The agents were driven by the language models Gemma 4 E2B and E4B (***Google DeepMind, 2026***) and by the decision model d1 3B (***Liquid AI, 2026***), all served locally by Ollama (https://ollama.com/). The same design could compare other models, or simulate different types of populations (e.g., clinical vs. healthy, young vs. old, typical vs. atypical).

Before running the study with these cohorts, we tested the Studyflow diagram with a simple simulated agent whose response probabilities were set in advance. These tests verified that each outcome of the analysis can be reached, that agents who do not complete the study are counted on the path they took, and that the analysis of the generated data recovers the effects built into the simulated responses (Table 8). They check the study from start to finish, including that the data are collected accurately, before it is run with real participants.

The Studyflow diagram of the study is shown in Figure 2. For convenience, we report the study in the four stages of its lifecycle shown in Figure 1 (Design, Run, Analyze, Report). These four stages are served by the same Studyflow diagram, which ensures consistency and continuity across them. The following sections describe how Studyflow supports researchers at each stage, using the example study as a concrete use case.

### Stage 1 (Design): the protocol is the diagram

The first part of the diagram (the Enrollment and Allocation lanes of Figure 2) describes consent, enrollment, and random allocation. It specifies the screening and eligibility criteria, the reasons for exclusion, and how the agents of a cohort are allocated to groups. The study has the structure of a randomized trial and follows the CONSORT phases (***Hopewell et al., 2025***). Its CONSORT participant flow, including the agents lost to follow-up, is a view of the diagram (Figure 6, panel B) and does not need to be drawn separately for publication. Listing 1 shows these elements in text form (Appendix 3).

Domain-specific elements state each design decision visually in the diagram. The start event references the consent document, so an ethics review panel approves the same document that human participants would see when they enroll. The screening task presents the comprehension check to the agent and holds a checklist that is later used to audit the study. The eligibility gateway lists the inclusion criterion, and its “yes” path tests the screening result with executable code rather than with a written label. The allocation gateway states the allocation rule and its parameters, and each group then follows its own path. The two groups are therefore visible in the control flow rather than hidden in code or in prose. Each element holds the values that the study uses when it runs. Because every such value has a place in the diagram, writing a study as a diagram also shows the decisions that its authors have not made, as values left empty or paths never taken, whereas prose simply leaves them out.

The example study uses only some of the design options that the notation provides. Its allocation gateway, for example, could also allocate by simple randomization, within strata, or by minimization, and conceal the allocation sequence until data collection finishes, as the CONSORT and SPIRIT guidelines recommend (***Hopewell et al., 2025***; ***Chan et al., 2025***). When a complex procedure, such as an adaptive staircase, is delegated to the external software that an element names, the run records what software was used and what that software decided.

The way these elements are *connected* is as much a part of the experimental design as the elements themselves. For example, attrition is drawn as paths in the control flow rather than annotated by hand. The “no” path of the eligibility gateway ends at the “Excluded” end event. Each session has an exit rule, drawn as a small double circle on its border. The rule is a boundary event, the standard BPMN mechanism for interrupting an activity (***Object Management Group, 2014***; ***Dijkman et al., 2008***). If more than 20% of a task’s test trials are left unanswered, the rule interrupts the session and the agent leaves the study. Similarly, a timer boundary event on the step at which an agent returns for session 2 closes the ten-minute return window. An agent who has not returned when the window closes leaves the study and is counted as lost to follow-up. The paths from the exit rules and from the return window all lead to a single end event, “Did not complete”, and each path is labeled with its reason and with a placeholder for the number of agents who took it. Because each path carries its own count, the CONSORT participant flow reports attrition by path, and by group up to the end of session 1, where the paths of the two groups merge.

As the study runs, the Studyflow runner counts how many times each element and path is reached, and the labels in the diagram can dynamically show these counts. The labels contain placeholders that are filled in from the study’s state variables. Each variable is a standard BPMN element, a property (i.e., a named value stored in the diagram) or, for a value kept for all agents, a data store (Materials and methods). The run writes to these variables as it proceeds, and afterwards a placeholder such as {X} is replaced by the value of the variable X. The registered plan and the final report are therefore the same diagram, before and after the run, the first with placeholders and the second with the values that the variables held at the end of the run.

### Stage 2 (Run): one interface for any agent

In the second stage, the study is executed to collect data from the agents. On each trial, the task presents stimuli and the agent responds. The diagram draws this exchange as a choreography task, whose two bands name the parties (the cognitive assessment software on top and the agent below; Figure 3). The interface between the study and the agent is therefore part of the protocol rather than hidden in custom code. Because the agent is a party of its own, the diagram also states who does what. Different roles (e.g., presentation software, agent, researcher) therefore cannot be confused.

**Figure 3.**
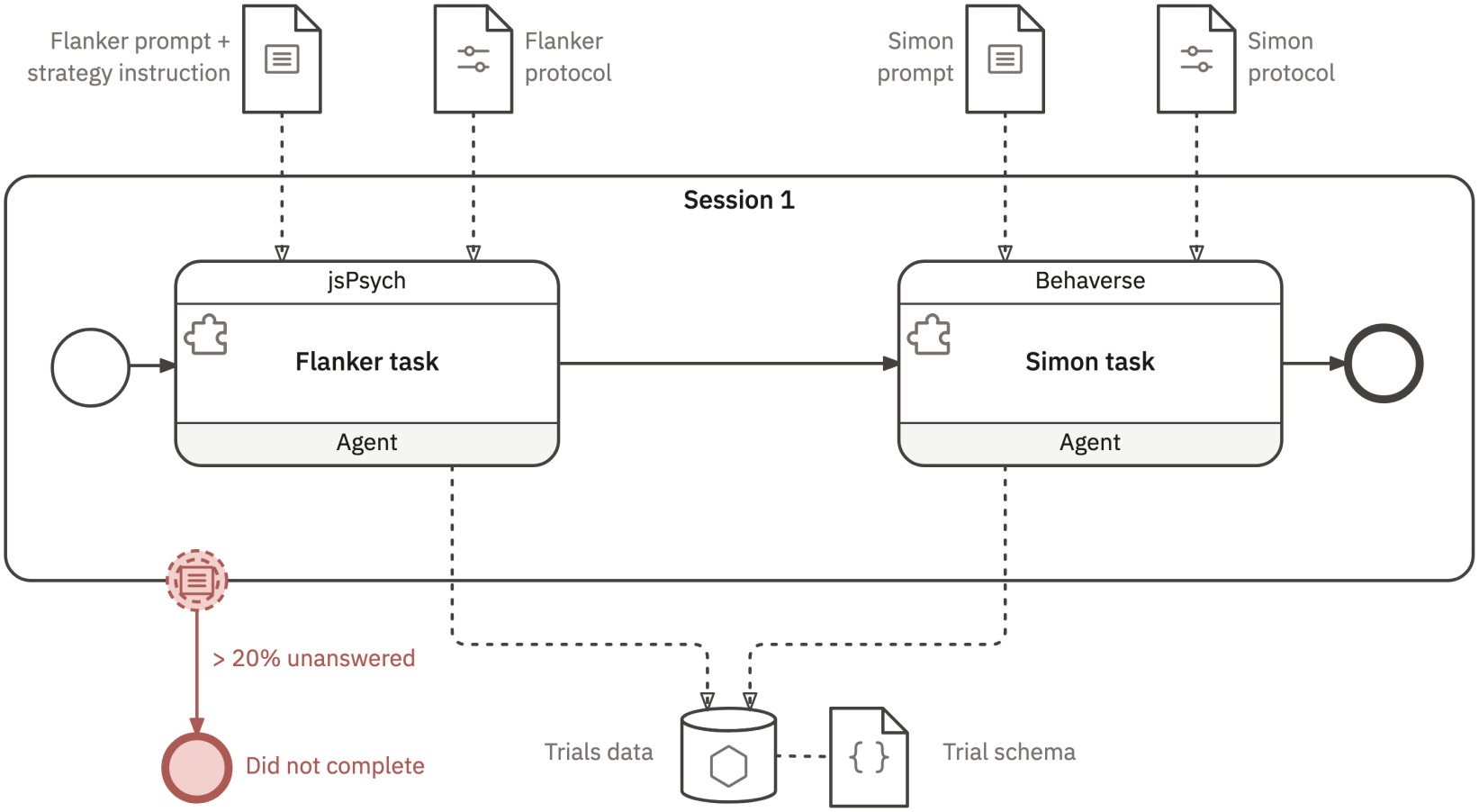
One interface for any agent (Stage 2, Run). Session 1 of the treatment group in Figure 2, shown expanded. The Flanker task (jsPsych) and the Simon task (Behaverse assessment battery) are choreography tasks. In each, the top band names the assessment software and the bottom band represents the agent that responds to each trial. Above each task are the prompt it sends to the agent and its protocol (the task’s settings). The prompt of the Flanker task for the treatment group contains the strategy instruction, which is the only difference between treatment and control groups in session 1 (session 2 is the same for both groups). If more than 20% of a task’s test trials are unanswered, the session’s exit rule (double circle) ends the session. Both tasks write their trials to the same dataset (“Trials data”), which is linked to its schema (***Behaverse Project, 2025***) and read by the analysis (Figure 5). Listing 2 shows this part of the diagram as text (Appendix 3).

The top band names the external assessment software, but its detailed implementation (i.e., the code that shows the stimuli, records the responses, and scores them) is not part of the diagram. Instead, the diagram references this code with a Uniform Resource Identifier (URI) in the activity’s implementation attribute. The same mechanism applies to any other external software the study calls. In the example study, the Flanker task is a jsPsych timeline (***de Leeuw, 2015***), that is, the ordered list of trials that jsPsych presents, and it references the html-keyboard-response plugin of jsPsych 8. The Simon task comes from the Behaverse assessment battery (***Behaverse, 2025***) and references version 26.11 of the battery. Each reference names the code and its version, and the settings passed to the activity are the arguments that the program receives. The diagram does not need to describe how these programs work. It only states where to find them and what to ask of them.

Combining two such external programs usually requires substantial custom work. At the level of the process, the experimenter has to hand each agent over from one program to the other, pass on the agent’s identifier and assigned group, and keep the order of the tasks and their exit rules consistent between the two platforms. At the level of the data, jsPsych writes one row per trial, with its own column names and conventions, while the Behaverse task writes tables in the Behaverse Data Model (***Behaverse Project, 2025***). The two outputs then have to be aligned by agent, session, and timing before an analysis can read them. In the example study, the diagram does this work. It specifies the order of the tasks and the group of each agent, and both programs present their trials to the same agent and write their records to the same dataset, in which each record carries the agent, the session, and the group. From the connections between activities and datasets, the runner derives how to align the outputs of the two programs. Two task programs can therefore run in one study without extra custom code (Figure 3).

To show what one of these tasks contains, Figure 4 compares a slide-style figure of the Simon task, drawn as such figures usually appear in publications, with its Studyflow diagram. The slide is intuitive but underspecified. Its timings are listed next to the screens without stating when each one starts (e.g., the 5s response window could start at the beginning of the trial or at the onset of the disk), the boundary between trials and blocks is left implicit, and the definition of a correct response is hidden in the analysis code. In contrast, the Studyflow diagram draws the trial itself, with its scoring rule and the dataset it writes, in a form that a machine can read and execute.

**Figure 4.**
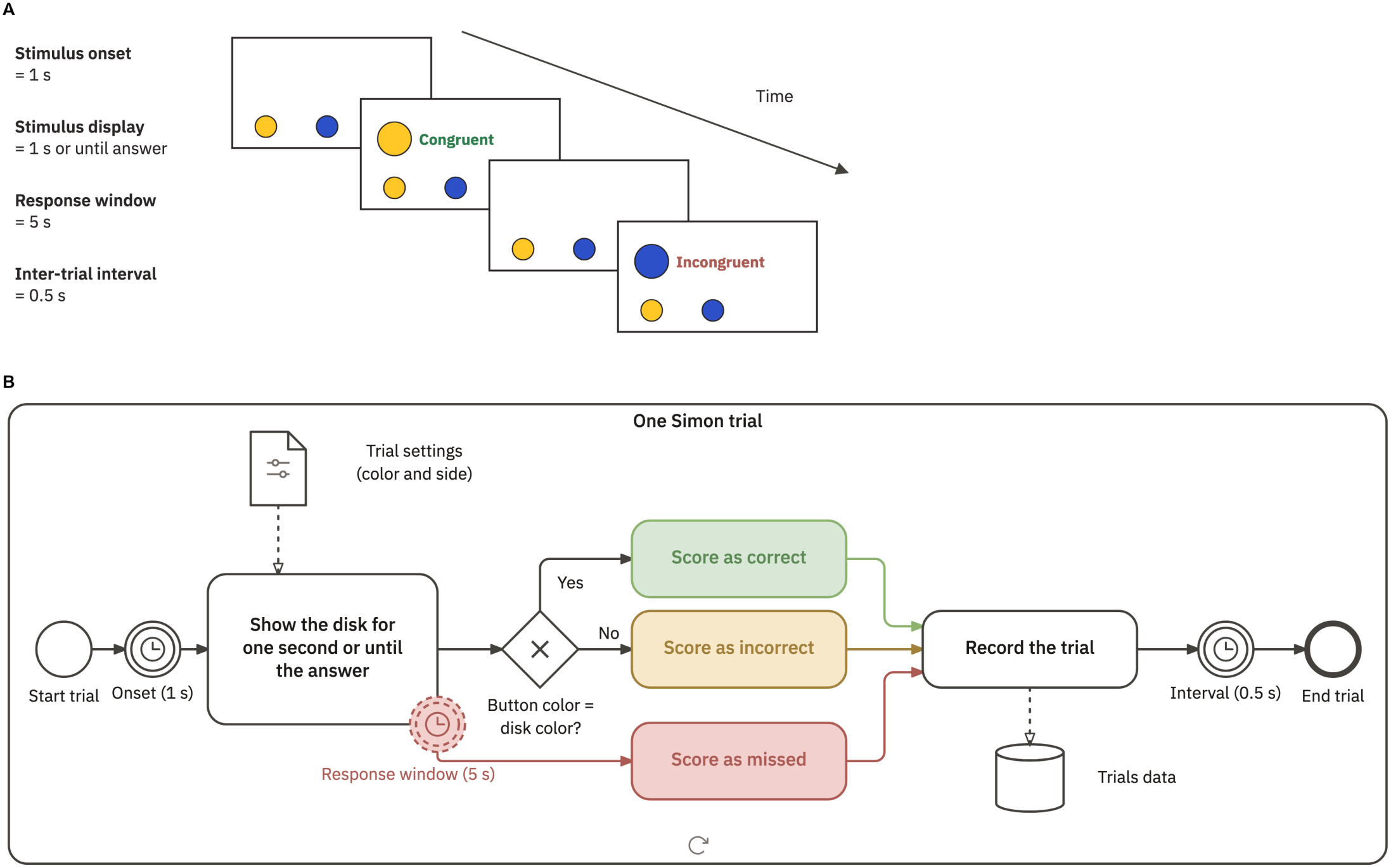
A Simon trial as a slide and as a Studyflow diagram. (A) A slide-style figure of a congruent and an incongruent trial. (B) One trial drawn as a subprocess, which repeats for each trial (circular arrow). The display reads the trial’s settings (the disk’s color and side), which make the trial congruent or incongruent. Timers set the stimulus onset (1s) and the inter-trial interval (0.5s). The display step shows the disk for 1s at most and waits for the answer, and a boundary timer on this element closes the 5s response window. A gateway scores the response, which is correct when the pressed button has the color of the disk, and a trial without an answer is scored as missed. One record step then writes the scored trial to the Trials dataset. These timings are for human participants, and agents had up to 30s per trial (Materials and methods).

The same study can be taken by human participants in a web browser, by a language model that receives each trial as text, by a vision model that reads the rendered screen, by a decision model, or by simulated agents whose response probabilities are set in advance, without any change to the protocol (Listing 3). Other kinds of recorded data are specified in the same way as the trials. For example, a study that records EEG during a task states the recording device, the electrode montage, and the event markers as elements of the diagram, together with the BIDS dataset they are written to. The task programs compute, and the diagram coordinates them. Who takes the study, and which data each step reads and writes, are stated in the diagram rather than buried in the code that connects the programs. Because the diagram also records each step of the run, a run that is interrupted, for example when a participant closes the browser or a model server returns an error, can resume from where it left off rather than restart from scratch.

We ran the example study with four such variants of the diagram, one for the simulated agent and one for each model, and the models received each trial on its own (i.e., without memory of earlier trials). All 48 agents of Gemma 4 E2B and of Gemma 4 E4B, and 47 of the 48 agents of d1 3B, returned in time and completed both sessions, and no allocated agent failed to complete the study (Table 2). The remaining d1 3B agent replied “NOT READY” to the comprehension check and was excluded before allocation. The runs took 17, 18, and 27 minutes, respectively.

**Table 2.** Agents and test accuracy in the runs with the three models. Accuracy is the share of an agent’s test trials answered correctly, with unanswered trials counted as errors, shown as mean (SD) over the agents of each group. No allocated agent left the study at any of its three exits (session 1, late return, session 2). Invalid answers and missed trials are counted in the run records.

| Model | Group | Allocated | Completed | Flanker accuracy, session 1 | Flanker accuracy, session 2 | Simon accuracy, session 1 | Simon accuracy, session 2 |
|---|---|---|---|---|---|---|---|
| Gemma 4 E2B | Control | 24 | 24 | 0.78 (0.07) | 0.79 (0.05) | 1.00 (0.00) | 1.00 (0.00) |
|  | Treatment | 24 | 24 | 0.63 (0.08) | 0.78 (0.05) | 1.00 (0.00) | 1.00 (0.00) |
| Gemma 4 E4B | Control | 24 | 24 | 0.54 (0.05) | 0.53 (0.04) | 1.00 (0.00) | 1.00 (0.00) |
|  | Treatment | 24 | 24 | 0.56 (0.07) | 0.54 (0.04) | 1.00 (0.00) | 1.00 (0.00) |
| d1 3B | Control | 24 | 24 | 0.61 (0.08) | 0.62 (0.09) | 0.73 (0.06) | 0.72 (0.05) |
|  | Treatment | 23 | 23 | 0.61 (0.09) | 0.63 (0.12) | 0.73 (0.09) | 0.75 (0.09) |

### Stage 3 (Analyze): the analysis is part of the diagram

In the third stage, the collected data are analyzed to answer the registered research question. The analysis is drawn in the same notation as the rest of the study, rather than kept in a separate script (Figure 5). The example study asks one question, whether the strategy instruction reduces the Flanker effect. The Flanker effect is an agent’s error rate on incongruent trials, on which the arrows around the middle arrow point the other way, minus its error rate on congruent trials, on which they point the same way. The question is therefore whether this effect is smaller in the treatment group than in the control group. A preregistration typically states such a research question in a single sentence and leaves the test, the threshold, and the exclusions open. In contrast, the diagram fixes each of them before any data are collected (Table 7).

**Figure 5.**
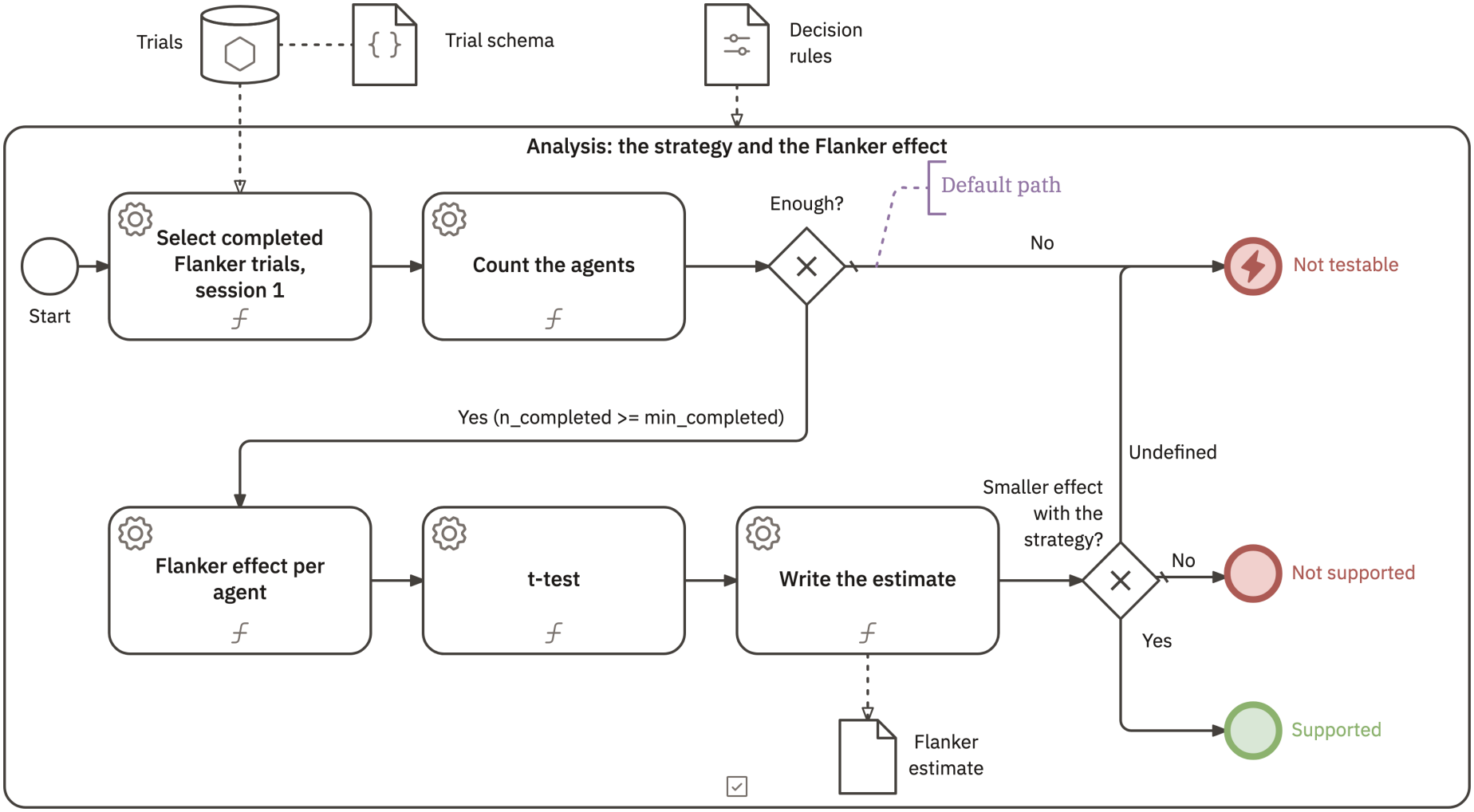
The analysis as data operations (Stage 3, Analyze). The analysis of Figure 2, shown expanded. Each box is an automated step that calls a function of an external library (e.g., pandas). The steps select the session 1 Flanker trials of the agents who completed both sessions and count those agents, compute one Flanker effect per agent, compare the two groups with a one-sided Welch t-test, and write each group’s mean effect together with the estimate. Dotted arrows show the data that the analysis reads and writes. The “Trials” dataset is linked to its schema (***Behaverse Project, 2025***), and “Decision rules” holds the two thresholds of the analysis (the alpha level and the minimum number of agents who completed both sessions). A first gateway sends the analysis to “Not testable” when too few agents completed both sessions, and a second gateway leads to “Supported”, “Not supported”, or “Not testable”. Listing 4 shows part of the analysis as text (Appendix 3).

Each operation names the external function that performs it, together with its arguments, using the same implementation attribute as in Stage 2. For example, the t-test names the SciPy function that computes it, and the diagram pins the version of SciPy (1.16.2). Because the diagram records which software was used, and in which version, the analysis is reproducible (***Peikert and Brandmaier, 2021***). Each external call could also run in a container, which fixes the rest of its environment. The diagram also defines the format of the data. The validator therefore rejects an operation that expects a data column the study will never record, even before any data are collected (***Hoyt and Gyori, 2024***).

Each research question then ends in a decision, drawn as BPMN gateways that select a path in the diagram. A first gateway sends a cohort that is too small for the t-test to the “Not testable” end event; otherwise, the t-test runs. A second gateway then leads to “Supported” or “Not supported”, or to “Not testable” when the t-test is undefined (e.g., when all Flanker effects are zero). Each possible conclusion (i.e., a claim statement) is therefore an end event of its own, drawn as a circle with a thick border at the end of its path. The executed diagram records which end event was reached, so each question ends in a claim statement selected by its registered decision rule, rather than in an estimate alone. Because these elements are fixed before any data are collected, the analysis is executed exactly as it was preregistered. Its exclusions are the same paths that the CONSORT flow reports (Stage 1), and because they are fixed in advance, they remove choices that an analyst could otherwise make after seeing the data (***Simmons et al., 2011***).

This particular example asks only a single research question (group differences in the Flanker effect in session 1). More questions and different types of questions can be specified in Studyflow. One can compute summary statistics for the different tasks and sessions (Table 2), test whether a smaller Flanker effect persists in session 2, or use a Bayes factor or an equivalence test instead of a *p* value.

What Studyflow further adds to current practices is that the whole study, from data collection to the claim statement, can be simulated before any data are collected. Because the outcome of a real run is not known in advance, we first ran the study with simulated agents, for which the correct outcome of the analysis was known, much as a model is checked by recovering parameters built into simulated data (***Wilson and Collins, 2019***). When a smaller Flanker effect was built into the treatment group, the question reached “Supported”. When both groups had the same effect, it reached “Not supported”. When a quarter of the simulated agents never returned for session 2, these agents were counted as lost to follow-up, and the decision was based on the agents who completed the study. Two further runs reached “Not testable”, one because too few agents completed both sessions and one because the t-test was undefined (Table 8). Each of these runs used the registered diagram with a few lines changed, namely the response probabilities of the simulated agent or one threshold. No test changed the analysis code or needed data from human participants.

Once the simulated runs had reached the outcomes built into them, we ran the same registered diagram with the three computational models, and the question reached “Not supported” with Gemma 4 E2B, “Supported” with Gemma 4 E4B, and “Not supported” with d1 3B (Table 3). With Gemma 4 E4B, the Flanker effect was smaller in the treatment group than in the control group (0.75 against 0.92), and the difference passed the registered test. With Gemma 4 E2B, the effect was larger in the treatment group (0.52 against 0.43), and with d1 3B the two groups did not differ reliably (0.65 against 0.67). Each of these claim statements was selected by the decision rule registered before any data were collected, and the executed diagram of each cohort records the path that led to it. As noted earlier, our goal with this example study is simply to demonstrate the capabilities of Studyflow; these results are not meant to support any scientific claim about the computational models or about human cognition.

**Table 3.** The registered test in the runs with the three models. The Flanker effect is an agent’s error rate on incongruent minus congruent test trials in session 1, averaged over the agents of each group. The difference (control minus treatment) was computed before rounding. It is shown with its two-sided 95% confidence interval (CI) and was tested with a one-sided Welch t-test. The registered decision rule then selected the claim statement (“Supported”, “Not supported”, or “Not testable”).

| Model | Flanker effect, control | Flanker effect, treatment | Difference (95% CI) | Welch *t* (df) | *p*, one-sided | Claim reached |
|---|---|---|---|---|---|---|
| Gemma 4 E2B | 0.43 | 0.52 | −0.08 [−0.17, 0.00] | −1.93 (41.0) | .97 | Not supported |
| Gemma 4 E4B | 0.92 | 0.75 | 0.18 [0.11, 0.24] | 5.23 (43.8) | < .001 | Supported |
| d1 3B | 0.67 | 0.65 | 0.02 [−0.07, 0.11] | 0.41 (40.0) | .34 | Not supported |

### Stage 4 (Report): views are generated, and deviations are found by comparison

Finally, the results are reported. This last stage closes the study lifecycle (Figure 2; Figure 6) and shows where the figures and values in the report come from and what changed since the preregistration.

**Figure 6.**
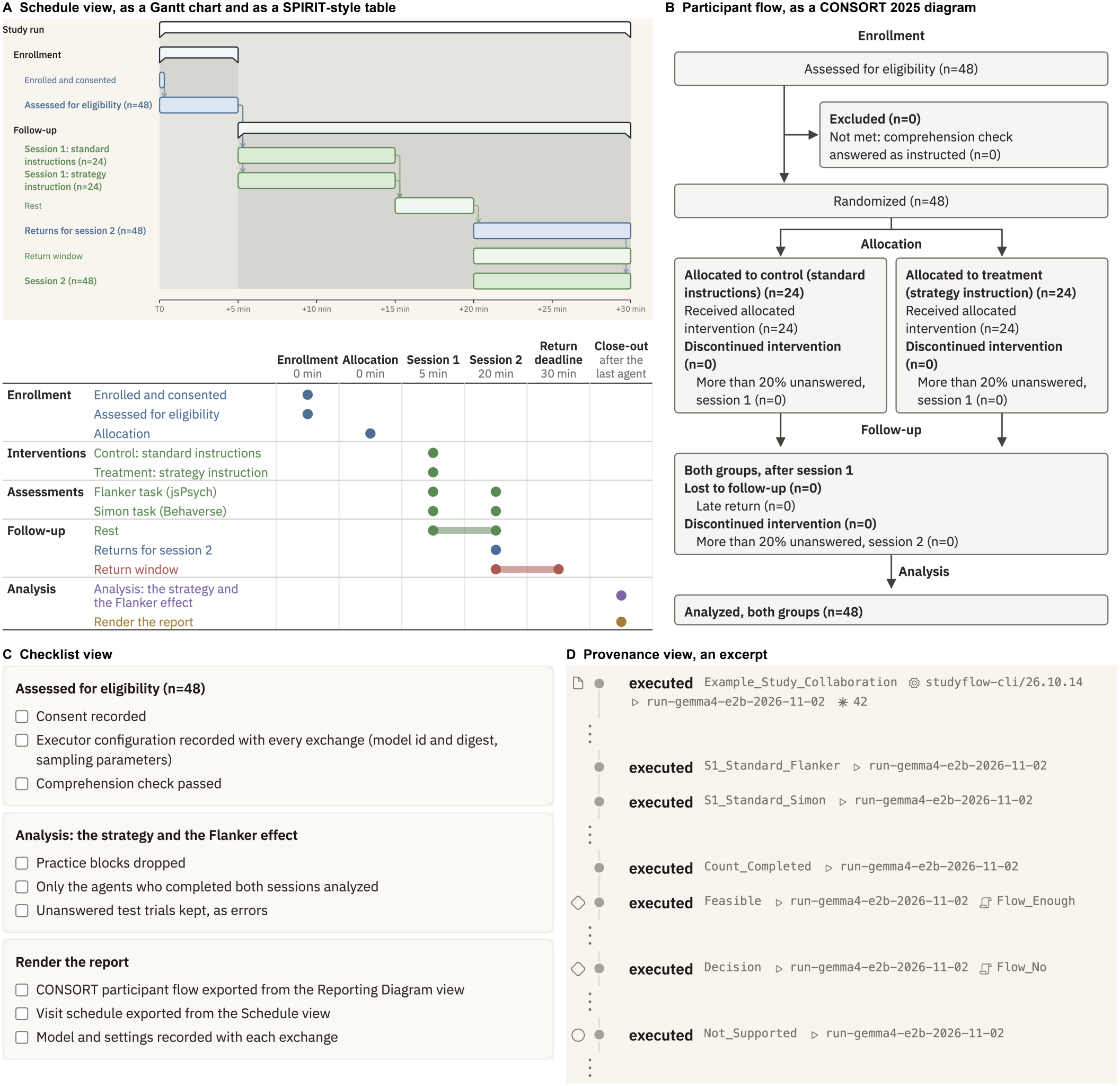
Four views of the executed diagram (Stage 4, Report). Each panel is generated from the executed diagram of the run with Gemma 4 E2B. (A) The Schedule view, as a Gantt chart (top) of the activities from enrollment to the end of the return window and as a SPIRIT-style table (bottom). (B) The Reporting Diagram view, as a CONSORT 2025 participant flow diagram (***Hopewell et al., 2025***) with the count at each exit. (C) The Checklist view, with the screening checklist, the analysis exclusions, and the reporting exports. (D) An excerpt of the Provenance view. It shows the run (its software, name, and seed) and the records of two tasks, of the agent count and the gateway that tests it, of the decision and the path it took, and of the claim statement reached.

A report presents two kinds of content, the results of the study and a description of how the study was done. The results, such as figures, tables, and fitted or trained models, are outputs of steps in the diagram. Each output is drawn as a data object that a step writes (e.g., the “Flanker estimate” of the analysis, Figure 5), so the diagram states which step produced it and from which data. When the Studyflow runner executes the analysis, it stores these outputs in the run repository, a Git repository that holds the executed diagram together with everything the run produced. A step that researchers carry out by hand, such as polishing a figure for the manuscript, is drawn as a manual task (e.g., “Render the report” in Figure 2), and its outputs are declared in the same way as automated ones. The same files can then be used outside the diagram, for example as a figure in the manuscript or as a model checkpoint shared online, and each of them can be traced back to the steps and data that produced it.

The description of the study is generated as views, which turn the executed diagram into the documents needed to report the study. Each view presents the same diagram to one audience, in a form that the audience already knows. Because the views are generated from the diagram rather than drawn by hand, they remain consistent by construction (Figure 6). The *BPMN* view shows all the information available about the study as a standard BPMN 2.0 diagram (Figure 2 shows it without the data flow). The *Schedule* view (Figure 6, panel A) places each activity on a time axis, as a Gantt chart or as a schedule of visits in the SPIRIT 2025 format (***Chan et al., 2025***). The *Reporting Diagram* view draws the diagram in the form that a reporting guideline expects, with its placeholders filled in from the study’s state (see Stage 1). It draws the CONSORT participant flow (Figure 6, panel B), and the diagrams of other guidelines can be added in the same way. The *Checklist* view lists the checklist of each element as items that an audit ticks off (Figure 6, panel C). The *Provenance* view shows the history of every change to the diagram since it was created, including each run (Figure 6, panel D). An exported image of the diagram (a PNG, TIFF, or SVG file) carries the whole diagram as embedded metadata and can be reopened for editing. A figure deposited with a paper is therefore the runnable study and its provenance, rather than a simple picture of it.

The same diagram can produce further documents and records. Because the items of a reporting guideline, such as CONSORT or SPIRIT, are attributes of the elements they cover, a study’s adherence to the guideline can be checked from the diagram rather than from the manuscript. The provenance record can also be exported in the W3C PROV standard (***Moreau and Missier, 2013***), packaged with the data as a Workflow Run RO-Crate for deposit in an archive (***Leo et al., 2024***), or exported as an event log that can be compared with the registered protocol (***Berti et al., 2024***).

Deviations from the preregistration are found in the Studyflow file itself. The file is plain YAML text that holds the diagram and its provenance together, so it works with version control systems. The registered diagram and the executed diagram are the same file at two points in time, and comparing them line by line shows everything that changed (Listing 5, Appendix 3). A run adds only its record, a few lines of provenance such as the computed values and a note on each element the run reached, and these lines are marked as the run’s record. In contrast, a change to the protocol itself, such as a new value for a property, appears as a changed line inside the element it belongs to, rather than as edits scattered through the nested XML in which BPMN diagrams are usually saved. Any such change is a deviation, and it cannot hide among the lines the run added. Each run also records a fingerprint of the protocol, a short code that changes with any edit to the protocol but not with the lines that a run adds. The validator recomputes this fingerprint to confirm that the protocol is still the one that ran. Comparing a registry entry with a published paper, both written in prose, offers no such check (***Claesen et al., 2021***; ***Cummins et al., 2026***), and current recommendations ask authors to record their deviations by hand (***Willroth and Atherton, 2024***).

#### What the comparison and the validator catch

Deviations and design faults are different kinds of changes. A deviation is a change after which the study still runs but no longer matches the registered study, so only a comparison with the registered diagram reveals it. A design fault is an error that makes the study unable to run as intended, and the validator should catch it before any data are collected. To test the comparison and the validator, we introduced changes of both kinds, one at a time, into a small study in which the participants who meet an accuracy criterion are compared between two groups with an equivalence test. The twelve deviations were of the kinds that audits of preregistrations commonly report (***Claesen et al., 2021***), such as fewer trials, a relaxed criterion, or a replaced outcome measure. The comparison flagged all twelve and showed where each change was made, whereas the validator flagged only two (Table 4). The comparison cannot, however, detect changes made outside the diagram, for example in the external software the diagram calls. Such changes can still be traced if the external code is kept in a public repository and the diagram pins its exact version, as it does for SciPy in Stage 3.

**Table 4.** Twelve deviations of the kinds that audits of preregistered studies report (***Claesen et al., 2021***), each introduced on its own into a small study. Any edit to the protocol changes the file, so comparing the modified and the original diagram flags all twelve and shows where each change was made. The validator checks only whether a study is well formed, so it flags just two. It warned that both conditions of the decision hold for accuracy in [0.7, 0.8), and it reported as an error that the exit for dropouts lies on no path.

| Deviation | Where the comparison showed it | Validator |
|---|---|---|
| Random seed changed, not reported | Seed of the study |  |
| Fewer trials per participant than registered | Settings of the task |  |
| Accuracy criterion relaxed | Conditions of both paths of the accuracy decision |  |
| Criterion relaxed on one path only, so the two conditions overlap | Condition of that path | Warning |
| Equivalence margin widened | Arguments of the test |  |
| Equivalence test replaced by a difference test | Implementation of the test |  |
| Primary outcome replaced (response time instead of accuracy) | Measures of the summary step |  |
| Per-participant summary step dropped | The removed step and its flow |  |
| Exclusion criterion added (age) | Condition of the eligibility gateway |  |
| Aggregation changed (sum instead of mean) | Arguments of the summary step |  |
| Column type changed in the data schema | Type of the column in the schema |  |
| Dropouts rerouted to the completion exit | Target of the dropout path | Error |

Of the fifteen design faults, thirteen were introduced into the diagram and two into an external Python script that it calls (Table 5). They included an analysis that reads a data column the study never records. The validator caught twelve, and the Studyflow runner caught two more when it executed the faulty analysis in a test run with simulated agents, that is, before any data are collected from participants. The one fault that went undetected, a difference test where the research question asks for equivalence, is a choice of statistical test, which no check of the diagram’s structure can judge.

**Table 5.** Design faults introduced one at a time, thirteen into a small study and two into an external Python script that a study calls (the two that the runner caught). The rows are grouped by the program that caught the fault and when. The runner reports a fault when the step runs, which a simulated run does before any data are collected.

| Fault | Check that reported it (severity) |
|---|---|
| **Caught by the validator, before the run** |  |
| An analysis step reads a column that the schema of its dataset does not define | Data schemas (error) |
| A step on no path from the start to an end | Connectedness (error) |
| Two steps joined by data flow instead of control flow | Edge endpoints (error) |
| A decision drawn as parallel paths, so that every path runs | Decisions (error) |
| A decision rule whose inequality is flipped | Decisions (warning and error) |
| A threshold changed on one path of a decision only, so the conditions overlap | Decisions (warning) |
| A decision that may take several paths at once (an inclusive gateway) | Decisions (warning) |
| A decision with a custom rule that names no software to apply it (a complex gateway) | Runner paths (error) |
| Two elements share an id | Reader (error) |
| A misspelled attribute | Reader (warning) and BPMN 2.0 schema (error) |
| **Caught by the validator, after the run** |  |
| An attrition count manually edited after the run | Flow consistency (error) |
| A parameter changed after the run | Protocol fingerprint (warning) |
| **Caught by the runner, in a simulated run** |  |
| A step pins a package version that the environment does not provide | Version pin (the step fails) |
| An analysis step reads a column that a derived table does not have | Column check (the step fails and names the closest column) |
| **Missed** |  |
| A difference test where the question asks for equivalence | None |

#### What the example study shows

The registered diagram fixed in advance how the research question would be decided. The simulated runs showed that the analysis recovers an effect built into the simulated data as well as its absence, that each claim statement is reached when the data call for it, and that agents who leave the study are counted on the path they took (Table 8). The runs with the three models then ended in the claim statements that the registered decision rule selected (Table 3). The example thus covers the whole study lifecycle in one diagram, which is at once the protocol as registered, the study as executed, and the record of what was done. It also replaces four documents that current practices produce by hand, namely the CONSORT flow, the schedule of visits, the checklist, and the deviation report. The abilities that each stage mentioned beyond the example, such as concealed allocation or a decision by a Bayes factor, are stated in a diagram in the same way.

## Discussion

Cognitive science, like other experimental fields, has difficulty replicating its studies, making them transparent to readers, and verifying that they were run as planned (***Open Science Collaboration, 2015***; ***Nosek et al., 2022***; ***Hardwicke et al., 2018***; ***Claesen et al., 2021***). Similar problems arise in data analysis and machine learning projects (***Kapoor and Narayanan, 2023***). We argued that a root cause of these problems is structural. A study’s processes are spread across multiple separate documents (e.g., a registry entry, ethics documents, experiment code, analysis scripts, and figures drawn for publication), and because most of these documents are not machine-readable, ensuring quality, transparency, and replicability is arduous. In such conditions, documents are often incomplete, inaccurate, or outdated, and they drift apart, creating ambiguity and preventing verification and replication (***Moher et al., 2010***; ***Rennie, 2001***).

The widely acknowledged need for better research practices has already changed how datasets are formatted, organized, and shared (***Gorgolewski et al., 2016***; ***Rübel et al., 2022***; ***Psych-DS Working Group, 2024***; ***Behaverse Project, 2025***). What is critically missing, we argue, are better procedures for managing and documenting the *processes* involved in research. Studyflow, the solution presented in this paper, describes a study’s processes in a single diagram that humans can understand and computers can execute. As demonstrated in this paper, this single diagram serves at once as the protocol, the runnable study, the data model, the analysis plan, the record of what was done, and the publication figures. Studyflow therefore provides a concrete and effective solution to several problems faced by current research practices.

### Key contributions of Studyflow to bettering cognitive science research

#### Consistency: with one source there is nothing to drift

When each artifact carries its own copy of a study’s parameters, the copies can drift apart, and information about the study becomes ambiguous, inaccurate, or wrong. Studyflow maintains only one file per study. The many documents that current practices produce, typically by hand, such as the participant flow, the study schedule, and checklists, serve different needs, sometimes of different stakeholders. Studyflow meets these needs while ensuring consistency, by replacing these documents with *views* generated from the information in the Studyflow diagram. This approach has further advantages. Generating views takes less effort and produces standardized outputs. Changing a study parameter automatically changes every view that uses it, so consistency holds by construction instead of depending on the effort of the authors.

#### Sharing and replication: the study itself is shared, not a description of it

With Studyflow, a study is shared as one file in an open format. This file holds the diagram and its provenance as plain YAML text (or as metadata embedded in a TIFF, PNG, or SVG image), exports to standard BPMN, and is read by open source tools. Current practices instead share a collection of files, such as protocol documents, figures, and custom code, which can be hard to find, to open without proprietary software, and to read as one study. Such a collection may also include files the study never used and omit files it did use. A Studyflow diagram references every resource the protocol calls, such as the task software, the analysis functions, the data, and the consent form, and its provenance record shows which ones each run used, when, and how.

The Studyflow file and the resources it references together form the runnable study. A replicator can therefore open, validate, and rerun the study rather than reconstruct it from prose and code. Each task and analysis step names the program and version it calls, and the run record keeps the random seed and the execution environment (***Moreau and Missier, 2013***), so a rerun can use the same software as the original run (***Peikert and Brandmaier, 2021***). Even a figure exported from the diagram carries the whole diagram as embedded metadata, so a figure deposited with a paper is the study itself rather than a picture of it. Reproducibility thus becomes a property of the study artifact, rather than relying on voluntary practices with limited adoption (***Hardwicke et al., 2024***).

#### Transparency: the coordination of a study is written down

A program both computes and coordinates its computations, setting their order, the conditions that decide which computation runs next, and the data each one uses (***Gelernter and Carriero, 1992***). Studies that share code usually share the computations, such as a task or a statistical test, but leave the coordination implicit in function calls, shared variables, and undocumented decisions. A Studyflow diagram writes that coordination down. It draws and states the order of the steps, the conditions that select a path, the exclusions, and the data each step reads and writes. Writing them down exposes what prose leaves out. Once the study runs, Studyflow records exactly what was done, next to what was planned.

#### Verifiability: checking a study no longer depends on reading the manuscript

Narrative reporting standards make verification costly and subjective, because assessing adherence means interpreting and comparing multiple non-standardized documents. Current recommendations ask authors to record by hand any deviations from their preregistrations (***Willroth and Atherton, 2024***). This is time-consuming and error-prone, and undisclosed deviations are common (***Goldacre et al., 2019***; ***Claesen et al., 2021***; ***Hardwicke and Wagenmakers, 2023***), even in a study that reported all of its analyses as preregistered (***Bak-Coleman and Devezer, 2024***). Large language models may help detect such deviations (***Cummins et al., 2026***), but their accuracy and trustworthiness remain to be established. In contrast, a Studyflow diagram is automatically verifiable. The validator checks that it is well-formed before any data are collected. The registered and the executed study are one file at two points in time, so a deviation shows up as a difference between them (Listing 5). Each research question ends in a claim statement (e.g., “Supported”, “Not supported”, or “Not testable” in the example study) that its registered decision rule selects, with exclusions fixed before any data are collected (***Simmons et al., 2011***). This extends to the whole process what structured preregistration did for the plan (***Peters, 2023***) and machine-readable hypothesis tests did for the claims (***Lakens and DeBruine, 2021***).

Because any edit to the protocol changes the Studyflow file, the comparison detects every deviation by construction; its value lies in showing where each deviation was made and what it changed (Table 4), much as version control systems do for code. Of course, this guarantee holds only if the registered diagram is deposited with a third party, such as a registry, where its authors cannot change it.

#### A shared language across stakeholders

A study involves people with different backgrounds and interests. An ethics review panel needs the plan, an analyst needs to know where each dataset came from, a reviewer needs the participant flow, a replicator needs the whole study, and participants need to know what they agree to. Studyflow serves each of them through distinct views of the same diagram, in a form that the audience already knows, such as a schedule, a checklist, or a CONSORT flow diagram (Figure 6, panel B). Because the views share one source, their readers share one understanding of the study, even when each audience attends to different aspects of that study.

Studyflow supports this shared understanding by being a diagram that both humans and machines can read. Current practices rely on prose and code. Prose is accessible to most people but open to interpretation (***Silberzahn et al., 2018***; ***Botvinik-Nezer et al., 2020***); code is unambiguous but does not serve all stakeholders well (e.g., not every member of an ethics review panel reads every programming language). In contrast, a Studyflow diagram is both accessible and unambiguous. It offers a picture of the study that non-technical readers can understand, and it contains structured plain text that technical experts can read, the validator can check, and the runner can execute. The picture and the text are two sides of the same coin. They describe the same study to every reader, in the form that suits each best. The diagram thus serves as a ubiquitous language for all stakeholders of the study (***Evans, 2003***).

#### Quality and efficiency: benefits arrive before publication

Studyflow can improve the quality of a study and make it more efficient to run, and these benefits arrive before any result is published. The validator checks the diagram for design faults, such as two decision criteria that overlap or an analysis that expects a data column the study will never store (Table 5). The whole study, including its analysis, can then be simulated, to confirm that the analysis recovers what was built in (Table 8). This extends the common advice to test a model on simulated data before collecting real data (***Wilson and Collins, 2019***) to the entire study. The figures common in publications, such as the participant flow diagram, are generated from the diagram rather than drawn by hand (***Hopewell et al., 2025***).

### Adopting Studyflow: the work involved

In the previous sections we listed various benefits of Studyflow for improving research practices. Here we briefly discuss how researchers can concretely adopt Studyflow, the hurdles they may face, and further benefits it may bring them personally.

#### Software we provide

We developed open source tools to create, validate, and run Studyflow diagrams (https://behaverse.org/studyflow). The Studyflow Modeler is a web application that runs in the browser, also offline, in which researchers create and edit diagrams, inspect the provenance of past runs, and generate views such as a schedule, a checklist, and common reporting diagrams. A diagram is saved as YAML text, as BPMN 2.0 XML that other BPMN editors open, or as a PNG or SVG image that embeds the whole diagram and can be reopened for editing. The modeler also imports experiments defined in other task software, e.g., jsPsych timelines (the ordered lists of trials that jsPsych presents), and exports to further formats, such as draw.io and LinkML. Runners execute a diagram in a web browser or in a local environment, and a local run stores its outputs and logs in a Git repository. The modeler includes a gallery of example studies, and the documentation provides an overview of the notation, a reference, and notes for developers.

#### Learning to use Studyflow

Using Studyflow requires learning a notation and the tools that read, write, and execute Studyflow diagrams. This takes some effort, but researchers are already familiar with many of the concepts involved, such as eligibility criteria, random allocation, exclusions, and flow diagrams. The tools and documentation described above support this learning, and further resources may be developed in the future. We believe the time invested will pay off quickly. The views remove the need to create several documents by hand, such as CONSORT flow diagrams, and Studyflow makes larger, more complex studies easier to manage, which is where current practices are particularly hard to maintain.

#### How Studyflow relates to current research practices

Studyflow fits existing practices, because it calls the tools a study already uses rather than replacing them (Figure 1). Experiment builders such as jsPsych (***de Leeuw, 2015***) and PsychoPy (***Peirce et al., 2019***) specify the trials, and workflow engines and workflow languages run and describe analysis pipelines at scale (***GitHub, 2019***; ***Di Tommaso et al., 2017***; ***Crusoe et al., 2022***). None of these tools, however, expresses the experimental study as a whole. Studyflow fills this gap by describing the complete study and calling task code and analysis functions as individual steps. Studyflow also complements data standards (***Gorgolewski et al., 2016***; ***Psych-DS Working Group, 2024***; ***Behaverse Project, 2025***) with a standardized description of the study processes (***Aguilar et al., 2022***; ***Momeni et al., 2026***) and could further enforce the use of data formats and standards.

#### Practical benefits for researchers

Studyflow may facilitate specific steps of the research work. Instead of producing schedule diagrams or checklists manually, Studyflow offers means to generate these automatically. Studyflow may also facilitate discussing a study with collaborators by aligning everyone’s understanding using one ubiquitous language rather than separate documents and scripts (***Evans, 2003***). Also, because the diagram is plain text, it works with version control systems, so changes to the diagram can be recorded, reviewed, and undone. Finally, the diagram supports data analysis. It links each dataset to a schema that serves as its data dictionary (***Behaverse Project, 2025***), and the records of different platforms can be written to one shared dataset, aligned, for example, by participant, session, and time. Thus, we believe that Studyflow can provide direct benefits to researchers and practitioners from the start of a study’s lifecycle.

### Limitations and future developments

The current version of Studyflow has obvious limitations. It is unclear, for example, whether all possible designs can be expressed in the notation. However, because Studyflow builds on BPMN and can further be extended, there would be options to address such cases as they arise (e.g., using another BPMN element or adding a new extension). Also, not everything in a study is necessarily best described as a Studyflow diagram. For example, the trial-level logic of a task may be better specified in a task builder.

While Studyflow itself is transparent and replicable, running a Studyflow diagram involves trusting the external software its activities reference. The run records what it can see of that software, such as its version, its environment, the arguments passed to it, and the number and classes of trials each task delivered, but whether a stimulus was shown as registered is beyond what validating the diagram can show. Studyflow could enforce good practices for such software, for example by requiring version-controlled code at a unique, persistent address, so that each reference from a diagram stays valid.

We have tested Studyflow with artificial agents. It has not yet been tested with human participants, and such studies may raise issues we have not anticipated. There are, however, no obvious reasons why Studyflow would not be able to handle such cases.

Finally, it is our belief that Studyflow diagrams are easier to read, write, and verify than the documents, figures, and scripts they replace. However, this has not been tested yet. Diagrams can make explicit the relations that a text leaves the reader to infer (***Larkin and Simon, 1987***), but classic comparisons of flowcharts and text gave mixed results (***Scanlan, 1989***; ***Shneiderman et al., 1977***). Future studies should test these potential benefits (e.g., within usability studies, ***Figl, 2017***) and possibly improve and extend various design aspects of Studyflow and its related applications (e.g., new elements, better icons, use of color, redesigning views).

### Conclusion

We believe Studyflow could be part of a new generation of research tools that scale up and improve experimental research in cognitive science and beyond. By giving the people and machines involved in a study one shared description of it, Studyflow eases their coordination, builds a shared understanding of the study, and increases its transparency and the trust in the validity of its results. As AI models become stakeholders in scientific studies (e.g., as research assistants or as participants, ***Dillion et al., 2023***), these properties will let science take full advantage of these new opportunities without compromising rigor and trust.

## Materials and methods

### Example study

#### Design

The example is a randomized study with two groups and two sessions separated by a rest period. Agents first answered a comprehension check, and those who replied as instructed were eligible. Eligible agents were allocated to a control group or a treatment group in permuted blocks of four (two to each group), in order of arrival at the allocation gateway. The control group received the standard instructions, and the treatment group’s Flanker prompt added a strategy instruction. Instructions are among the oldest manipulations in human experiments (***Heitz, 2014***), and a prompt that gives an artificial agent a disposition, or that reminds it of the task rule, carries the same manipulation over to language models.

In session 1, each agent did the Flanker task and then the Simon task. After a five-minute rest, the agent was expected to return for session 2 within a ten-minute return window. In session 2, both groups did the two tasks again with only the standard instructions. Apart from the strategy instruction, both groups received the same instructions, response options, and stimuli, and no correctness feedback was given on test trials. The contrast therefore estimates the effect of the added strategy instruction on the Flanker effect in session 1.

The agents were not told which group they were in. The investigators were not blinded to group allocation, and the software allocated the agents, scored trials, and ran the analysis without human intervention.

#### Artificial agents

The participants were artificial agents. We ran three cohorts of 48 agents with Studyflow 26.11, one for each of three models served locally by Ollama. Two were small variants of the language model Gemma 4 (***Google DeepMind, 2026***), E2B and E4B, and the third was the decision model d1 3B (***Liquid AI, 2026***). Each agent completed the tasks in an independent session and kept no memory between messages, so the model received each trial on its own, with only the task’s instructions. Gemma 4 answered under its default sampling settings (temperature 1, top-p 0.95, top-k 64), with a new random seed drawn for every request. The answers of d1 were drawn from its output probabilities.

Every exchange recorded the model’s name, version, and settings and, for d1, the probability of each response option and the sampled response. The run record kept the full text of every request to a model and of its reply. A fourth variant of the diagram replaced the model with a simulated agent, which answered each trial correctly with a probability that the diagram defined for each task and condition. The four variants differ only in the agent’s pool (Listing 3, Appendix 3).

#### Tasks

Each trial was an exchange between the task software and the agent, drawn as a choreography task (Figure 3). The trial was sent individually, with the task instruction, the stimulus as text, and the allowed response options (Table 6). Flanker trials stated the row of five arrows as arrow characters, and Simon trials stated the disk’s color and side as text. For human participants, a Flanker stimulus stays on the screen until the response or for 2s, with 0.5s before the next trial. A Simon disk appears 1s after trial onset, with 5s to respond and 0.5s before the next trial starts. Artificial agents were given up to 30s per trial to respond, and their response times were recorded.

**Table 6.** Task specification of the example study, as the diagram describes it. Each session presents both tasks, and the trial counts are per session. Practice trials are not analyzed.

|  | Flanker (***Eriksen and Eriksen, 1974***) | Simon (***Simon, 1969***) |
|---|---|---|
| Software | jsPsych 8 (***de Leeuw, 2015***), html-keyboard-response plugin | Behaverse assessment battery (***Behaverse, 2025***), WhichOne instrument |
| Practice trials | 4 | 4, with feedback |
| Test trials | 20 (10 congruent, 10 incongruent) | 20 (10 congruent, 10 incongruent) |
| Balanced over | Direction of the middle arrow | Correct button |
| Stimulus, as text | A row of five arrows | The disk’s color and side |
| Response | Left or Right, the direction of the middle arrow, whatever the direction of the arrows around it | The button whose color is the disk’s color, wherever the disk appears |
| Effect | Incongruent minus congruent error rate | Incongruent minus congruent error rate |

**Table 7.**
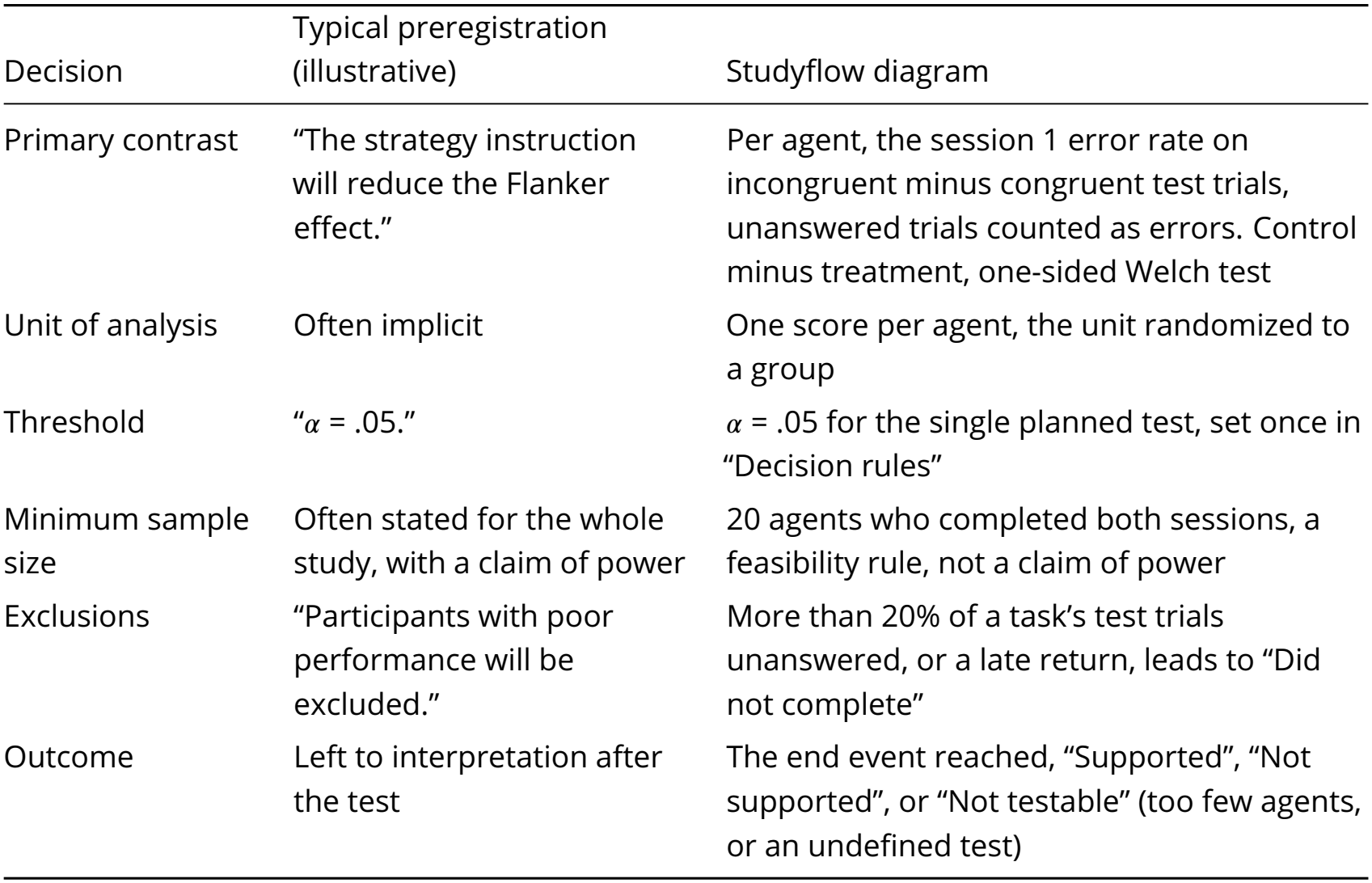
The registered decisions of the example study’s question, whether the strategy instruction reduces the Flanker effect, as a typical preregistration might word them and as the Studyflow diagram fixes them (Figure 5). The middle column is illustrative, not quoted from a particular preregistration.

| Decision | Typical preregistration (illustrative) | Studyflow diagram |
|---|---|---|
| Primary contrast | “The strategy instruction will reduce the Flanker effect.” | Per agent, the session 1 error rate on incongruent minus congruent test trials, unanswered trials counted as errors. Control minus treatment, one-sided Welch test |
| Unit of analysis | Often implicit | One score per agent, the unit randomized to a group |
| Threshold | “*α* = .05.” | *α* = .05 for the single planned test, set once in “Decision rules” |
| Minimum sample size | Often stated for the whole study, with a claim of power | 20 agents who completed both sessions, a feasibility rule, not a claim of power |
| Exclusions | “Participants with poor performance will be excluded.” | More than 20% of a task’s test trials unanswered, or a late return, leads to “Did not complete” |
| Outcome | Left to interpretation after the test | The end event reached, “Supported”, “Not supported”, or “Not testable” (too few agents, or an undefined test) |

**Table 8.** Runs of the example study with 48 simulated agents whose correct outcomes are known in advance. The exit threshold is the share of a task’s test trials that may go unanswered before the session ends. The difference is the Flanker effect of the control group minus that of the treatment group, with its two-sided 95% confidence interval (CI). “Not testable” was expected in the fourth run because too few agents completed both sessions, and in the fifth because the test is undefined.

| Simulated agents | Exit threshold | Completed, control / treatment | Did not complete | Difference (95% CI) | Welch *t* (df) | Expected claim | Claim reached |
|---|---|---|---|---|---|---|---|
| Planted effect | 20% | 24 / 24 | 0 | 0.20 [0.11, 0.28] | 4.80 (32.7) | Supported | Supported |
| No effect | 20% | 24 / 24 | 0 | 0.07 [−0.02, 0.16] | 1.57 (38.0) | Not supported | Not supported |
| Planted effect, a quarter never return | 20% | 19 / 17 | 12 late return | 0.16 [0.07, 0.26] | 3.57 (26.8) | Supported | Supported |
| Planted effect, any unanswered trial ends the session | 0% | 8 / 7 | 24 in session 1, 9 in session 2 | not computed | not computed | Not testable | Not testable |
| Every trial answered correctly | 20% | 24 / 24 | 0 | 0.00 [0.00, 0.00] | undefined | Not testable | Not testable |

**Table 9.** Common design patterns in experimental research and how a Studyflow diagram states each.

| Design pattern | How a Studyflow diagram states it |
|---|---|
| Random allocation, simple or in permuted blocks, at a ratio | A randomization gateway and its rule |
| Stratified allocation, minimization, alternation | Attributes of the randomization gateway |
| Concealed allocation | The gateway holds only a digest of its random seed, and the executed diagram reveals the seed |
| Counterbalanced task orders | One path of a randomization gateway per order, with earlier orders kept in the study state |
| Conditions, order, and timing of trials within a task | Task parameters, a data object linked to the task; the rest stays in the task software |
| Consent | The start event |
| Questionnaires | Questionnaire tasks |
| Completion codes | Attributes of the end event |
| A delay between sessions | A timer event, or a rest event with more settings |
| Adaptive procedures (staircases, sequential designs) | An external script that the element references |
| Recorded data | Datasets with their schema, linked to the elements that write them |
| Analysis | Activities that call external library functions |

#### Scoring and exclusion

The data of each trial include the agent, session, group, task, response, whether the trial was answered, and correctness. Invalid and missing responses were both scored as unanswered and counted as errors. Practice trials were not scored. After each task, the share of unanswered test trials (out of 20) was recorded for the session. A conditional boundary event, the session’s exit rule, ended a session when the share of unanswered trials exceeded 20%, and the agent left the study at “Did not complete”. A timer boundary event did the same for an agent who had not returned before the return window of session 2 closed. An agent whose answer to the comprehension check did not contain READY, or also contained NOT (as in NOT READY), was excluded before allocation. Low accuracy was not an exclusion criterion.

#### Sample size

We chose 48 agents per cohort to demonstrate the tools, not from a power analysis. The analysis of each cohort required at least 20 agents who completed both sessions. Excluded agents and agents who did not complete the study were not replaced.

#### Statistical analysis

We analyzed each cohort on its own and did not compare the cohorts with one another. The question asked whether the Flanker effect was smaller in the treatment group than in the control group. The analysis used the session 1 Flanker test trials of the agents who completed both sessions. Each agent’s Flanker effect was *F_i_* = *e_i_*_,incongruent_ − *e_i_*_,congruent_, its error rate on incongruent trials minus that on congruent trials. The difference in mean Flanker effect, Δ = *F̅* _control_ − *F̅* _treatment_, was tested with a one-sided Welch t-test at *α* = .05 and is reported with its two-sided 95% confidence interval. Note that the Welch test does not assume equal variances in the two groups. The analysis ran in Python 3.14, with pandas 2.3.3 for the data operations and SciPy 1.16.2 for the test. The question was “Supported” if Δ was positive and its *p* value was below *α*, “Not supported” otherwise, and “Not testable” if fewer than 20 agents completed both sessions or if the test was undefined (e.g., when every effect was zero). Accuracy in session 2 and on the Simon task is illustrative and not part of the analysis. Table 7 sets these rules beside the wording that a preregistration might use.

### Validation

#### Simulated runs

We first tested the analysis on simulated agents whose correct outcomes were known in advance (Table 8). Agents with a planted effect answered congruent Flanker trials correctly with probability .95, and incongruent ones with .75 in the control group and .90 in the treatment group, so the planted Flanker effect was .20 in the control group and .05 in the treatment group. Agents with no effect answered incongruent Flanker trials with .80 in both groups, so the strategy instruction changed nothing. Both kinds answered congruent and incongruent Simon trials correctly with probability .95 and .85, respectively, in both groups and left one trial in fifty unanswered, so that the runs also tested how unanswered trials are scored and when the exit rules end a session. Two further runs used the agents with a planted effect. In the first, a quarter of them never returned for session 2, and in the second, the threshold of the exit rules was lowered to 0, so that any unanswered trial ended the session. In a fifth run, the agents answered every trial correctly, so every Flanker effect was zero and the test was undefined. In these runs, the Simon task ran in the Behaverse assessment battery, and the Flanker task ran in jsPsych. All five runs used seed 42. These simulated runs test only that the analysis and its failure paths work as registered, not statistical power (***Morris et al., 2019***; ***Wilson and Collins, 2019***).

#### Deviations and design faults

The twelve deviations (Table 4) were each introduced on their own into a copy of a small study, in which the participants who meet an accuracy criterion are compared between two groups with an equivalence test. The fifteen design faults (Table 5) were likewise introduced one at a time, thirteen into a small study and two into an external Python script that a study calls. A change counted as found by the validator when the validator reported it as an error or a warning, and as found by the comparison when the line-by-line comparison of the changed and the original diagram showed it.

### Reproducibility

Every random draw that the diagram makes is keyed by the study’s seed (Execution), so a rerun with the same seed makes the same draws, such as the allocation of each agent. Randomness inside an external task must be recorded by the task software. jsPsych drew each agent’s Flanker order from the seed defined in the study, so it repeated on a rerun, whereas the Behaverse task drew the Simon order from its own internal seed, so that order differed between runs.

Gemma 4 samples its responses with a new seed for every request. Replaying the identical requests repeated 87.3% of the answers of Gemma 4 E2B and 91.9% of those of E4B. The responses of d1 are drawn by the runner from the probabilities that the model returns and repeat exactly whenever the model returns the same probabilities. Reproducing the analysis requires the registered and executed diagrams, the trial data, and the pinned external packages installed. Re-administering the protocol also requires the external task materials and the same versions of the Behaverse task and jsPsych.

### Language specification

This section gives the formal specification of the notation. How the reference tools implement it is documented with each release (***Studyflow, 2026***).

#### Study model

We treat a study as a graph whose nodes are the diagram’s events, activities, gateways, and data elements and whose edges are its control, data, and message flows. Formally, a study is a typed directed multigraph (i.e., two nodes may be joined by more than one edge) *S* = (*N*, *E*, src, tgt, *τ*, *λ*) over a schema Σ. *N* and *E* are finite sets of nodes and edges, and src, tgt ∶ *E* → *N* give each edge its source and target. The schema fixes the node types *T_N_* and the edge types *T_E_*, the typing *τ* gives each node and edge its type, and the attribution *λ* gives each element the attributes its type allows, such as the allocation rule of a randomization gateway or the onset and duration of an activity.

BPMN sequence flows *E*_seq_ describe the control-flow graph *G*_ctrl_ = (*N*, *E*_seq_), and BPMN data associations *E*_assoc_ describe the data-flow graph *G*_data_ = (*N*, *E*_assoc_). The two graphs share nodes, *N*, but no edges. The control flow connects activities and says what is executed next, and the data flow connects data elements to activities and says which activity reads or writes which data. Message flows connect pools and carry the messages between them (Execution). Executing *S* is a walk over *G*_ctrl_, that is, the run follows the arrows from the start event, and a data manipulation is a path through *G*_data_.

Data elements are of two kinds. *Datasets*, such as the recorded trials, are drawn as data objects and data stores. *Variables* hold the values that the study reads and writes while it runs, such as an allocated condition or a count of failed trials, and where a variable is declared decides how long it lives, as in BPMN. A property of a participant’s process lasts for one participant, and a property of a subprocess for one pass through it. A variable that the study keeps for all its participants, such as how many it excluded, is a data store, which every pool shares and which persists across runs. An activity writes a variable through a data-flow edge, and other elements read it by its name (e.g., the placeholder {X} in a label).

Unlike the directed acyclic graphs of most workflow engines, *G*_ctrl_ may contain cycles, because experimental procedures repeat steps. They also contain interrupts and exchanges between parties, which BPMN expresses as boundary events, message flows, and choreography tasks.

#### File formats

A diagram is communicated between people and tools in three forms, each of which holds the whole study. The text form is a plain-text YAML file, which converts without loss to and from standard BPMN 2.0 XML, the form that generic BPMN tools read. An exported image (PNG, TIFF, or SVG) embeds the diagram as metadata, so a published figure can be opened, checked, and run.

#### Well-formedness

Only well-formed diagrams are considered executable. A study is well-formed when (1) its types validate against the Studyflow schemas, (2) control flow joins events, activities, and gateways, data flow joins a data element to another data element or to one of those elements, and every property is accessed only where an enclosing scope declares it, (3) every event, activity, and gateway lies on a path from a start event to an end event, and (4) its BPMN 2.0 export is valid XML. A well-formed study can still have a run that stops with an activity left waiting. Ruling this out is the stronger property of soundness (***van der Aalst et al., 2011***).

Before a run, the validator checks well-formedness, reports as errors the BPMN constructs that a run does not read, warns where two steps on concurrent paths write the same value, checks every data column that an operation names against the schema of the dataset it reads, and explores the ways the study can unfold. This exploration is a simulation that walks the study without running it, with one instance of each pool, and treats each decision as a random choice. It warns about a parallel join that waits for a token that can never arrive, a pool that waits for a message no pool can still send, and a message that nothing receives, each with the exact choices that lead to it. The exploration is bounded in the number of walks and in the passes it takes through a loop. A study that passes is therefore sound only over the simulated walks. For the example study, the validator walked all 36 ways a run can unfold within its bounds.

#### Views and provenance

Each audience reads the study through a view. A view first selects elements with a predicate *p*, the mapping *π_p_*(*S*) = {*x* ∈ *N* ∪ *E* ∶ *p*(*x*)}, which keeps their attributes, and then renders them, possibly with the recorded state and provenance (e.g., a variable updated when the diagram was modified or executed). Neither step changes *S*, so every view agrees with the diagram by construction.

Before a run, a diagram is the plan, its prospective provenance, and during the run it receives the record of what happened, its retrospective provenance (***Freire et al., 2008***; ***Lim et al., 2010***; ***Moreau and Missier, 2013***). The run writes the software versions, the random seed, decisions, and the study state into the diagram, and keeps the detailed record of every step, data item, and event beside it in a Git repository. Each provenance record is stored as a Git commit. Records export to PROV-O (***Moreau and Missier, 2013***), and an interrupted run resumes from its records, as durable workflow engines are expected to do (***Burckhardt et al., 2021***).

After a run, the validator checks the state of every element and whether the protocol is still the one the run walked. For this second check, each run records a fingerprint of its protocol. The fingerprint is a cryptographic digest (i.e., a short code computed from the content) of the file, leaving out the run state and provenance records, the graphical drawing (lanes included), progress, and checklist completion. Any other edit changes the fingerprint, and the validator recomputes it to compare it with the recorded one. Whoever edits the file can also recompute the fingerprint, so only a comparison with a registered copy kept elsewhere shows that the protocol did not change. As for any preregistration, what was registered and when is shown by where the file was deposited before the run.

#### Execution

Executing a well-formed diagram is a walk over its control-flow graph *G*_ctrl_. The walk is deterministic given its initial state, which includes the start event and the random seed, and the inputs it receives from external systems, in the order they arrive. A run is a sequence of configurations *κ_n_* = (*m_n_*, *q_n_*, *s_n_*, *v_n_*, *g_n_*). Here *m_n_* is where the tokens stand (i.e., the elements currently running); *q_n_* holds the messages sent along each message flow and not yet taken; *s_n_* is the study state (global variables); *v_n_* is the node state (local variables); and *g_n_* is the state of the pseudo-random generator. Each step moves one token from *m_n_* and is a transition

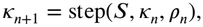

where *ρ_n_* is the input recorded at step *n*, such as an agent’s response, a message, or a timeout.

Tokens, splits, and joins behave as in BPMN (***Object Management Group, 2014***). Each pool starts with one token, and pools exchange messages only along message flows, each a queue that the walk holds. A randomization gateway draws from *g_n_*, an activity consumes the agent’s input *ρ_n_*, and a subprocess opens a scope instance that closes when the subprocess completes. Every condition that a gateway or an event evaluates is written in FEEL (***Object Management Group, 2021***), the expression language of DMN, BPMN’s sibling standard, so conditions are readable and independent of the program that evaluates them.

When a split gives a pool several paths, which path steps first depends on when the agents on those paths answer. Every random draw is keyed by the study’s seed, the gateway, the participant, and the visit (how many times that participant has reached the gateway), so this order does not change what any path draws. A value that two such paths both write is set by the step that finishes last, and the validator warns about it. The record keeps the order of the steps, so a run replayed from the record takes the same steps.

The walk follows the execution semantics of BPMN 2.0 but reads a few constructs differently. A conditional boundary event is read when its activity’s step finishes, and signal, escalation, compensation, link, and cancel events are not read, because each acts on steps away from where it is drawn. Other departures address one limit of BPMN, which treats each process instance as a separate case, whereas a study relates many participants to one allocation sequence, one cohort, and one analysis (***van der Aalst, 2019***). In BPMN, data that outlive a process instance are kept in data stores (***Object Management Group, 2014***). The study’s state, such as its counts, is kept in the same way and shared by all instances of a pool of several participants, and every pool also shares the data objects. A message out of such a pool is sent once, after the last instance, so that a step for the whole cohort, such as the analysis, starts once. The validator warns about or refuses each departure that could surprise an author.

#### Common designs

Table 9 lists designs that experimental research commonly uses and how a diagram states each. A step handed to external software, such as an adaptive staircase, is recorded in full but cannot be checked by the validator before the run.

### Use of generative AI

The authors used Anthropic’s Claude models to edit and review the text of this manuscript and the code of the software tools. The authors reviewed and revised all text and code and take full responsibility for the content. Language and decision models are also part of the study. Gemma 4 and d1 were used as the artificial cohorts of the example study. No AI tool is an author.

## Data availability

All data and scripts of this study are archived at https://github.com/behaverse/studyflow-paper/releases/tag/v26.11, including:

- The variants of the example study (one for each of the three language models and one for the simulated agent), the outputs of each model, the generated data, and the analysis scripts.
- The simulated runs and the test scripts.
- The Studyflow diagram for the small study and its planted deviations.

The Studyflow notation and tools (RRID:SCR_029273) are open source under the MIT license. The modeler is available at https://behaverse.org/studyflow, and the source code at https://github.com/behaverse/studyflow-modeler, whose tests include the design faults. The figures in this paper were exported from version 26.11 of the modeler software.

## Author contributions

MA, Conceptualization, Data curation, Formal analysis, Methodology, Project administration, Software, Validation, Visualization, Writing – original draft, Writing – review and editing

HA, Conceptualization, Data curation, Validation, Writing – original draft, Writing – review and editing

PCL, Conceptualization, Funding acquisition, Investigation, Methodology, Project administration, Resources, Supervision, Validation, Visualization, Writing – original draft, Writing – review and editing

## Competing interests

The authors declare no competing interests.

## Ethics

No human participants took part in this work. The example study’s participants are artificial (small language and decision models, and simulated agents that tested the analysis), and the human-facing elements of its protocol (e.g., consent) were not used by any person. No ethics approval was required.

## Funding

This work was supported by the Luxembourg National Research Fund (FNR), grant ATTRACT/2016/ID/11242114/DIGILEARN to Pedro Cardoso-Leite. The funder had no role in study design, data collection and interpretation, or the decision to submit the work for publication.

## Appendices

## Appendix 1. Extended literature review

The Introduction describes two ways in which the artifacts of a study fail to describe it. Some decisions are stated in no artifact, and copies of other decisions drift apart. This appendix first reviews the evidence for both across the four stages of a study. It then reviews the approaches that address parts of the problem, from workflow engines and experiment builders to evaluation harnesses for artificial agents, and closes with the design principles that these findings imply (Appendix 1—table 1).

### Evidence across the stages of a study

#### Design

Preregistration fixes decisions before the data are seen, but a plan written in prose can still leave them open. In a comparison of 53 preregistrations, a structured template restricted researchers’ freedom more than an unstructured one, yet neither format removed it. Coders agreed on the number of hypotheses in only 14% of the plans (***Bakker et al., 2020***). Adoption of preregistration and of other transparency practices also remains limited (***Hardwicke et al., 2024***).

#### Run

A Methods section is meant to let others repeat a procedure, but audits find that it often cannot. Across 241 fMRI articles, many did not report critical details of the experimental design, data acquisition, or analysis (***Carp, 2012***). When the Reproducibility Project in cancer biology set out to repeat 193 experiments, none was described in enough detail to design a replication protocol from the paper alone, so the original authors had to be asked for clarification (***Errington et al., 2021***). The large replication project in psychology likewise used the original materials whenever they were available, rather than rebuilding each study from its published description (***Open Science Collaboration, 2015***). Details that a Methods section treats as incidental can also change what participants experience, because the same experiment runs with different timing precision depending on the software, the operating system, and the browser (***Bridges et al., 2020***; ***Anwyl-Irvine et al., 2021***).

#### Analyze

Analysis decisions are among the most consequential and the least fixed in advance. Undisclosed flexibility in data collection and analysis can make almost any result significant (***Simmons et al., 2011***), and the same data processed in different reasonable ways can support different conclusions (***Steegen et al., 2016***). Given one question and one dataset, 29 teams returned odds ratios from 0.89 to 2.93 (***Silberzahn et al., 2018***), and 70 teams analyzing one neuroimaging dataset used no two identical workflows (***Botvinik-Nezer et al., 2020***). Sharing the data does not settle the analysis either. Of 35 articles with open data, only 11 could be reproduced without help from their authors, and 13 could not be fully reproduced even with that help (***Hardwicke et al., 2018***). Of 14 articles with open data badges, only six shared their analysis code, and only one could be reproduced exactly (***Crüwell et al., 2023***).

#### Report

Even when a plan is registered, the published report often departs from it without saying so. Of 67 clinical trials whose outcome reporting was audited, only nine reported their outcomes faithfully (***Goldacre et al., 2019***). Of 27 studies published with a Preregistered badge between 2015 and 2017, 25 deviated from their preregistration, mostly in sample size, exclusion criteria, and statistical analysis, and only one disclosed all of its deviations (***Claesen et al., 2021***). Reporting guidelines do not close the gap on their own. In a randomized trial of 1689 manuscripts submitted to a journal, asking authors to complete the ARRIVE checklist did not improve compliance with the guidelines, and no manuscript in either group complied fully (***Hair et al., 2019***). More generally, endorsing a guideline is not the same as following it (***Percie du Sert et al., 2020***). Psychological Science now makes transparency the default and has editors check it (***Hardwicke and Vazire, 2024***), and current guidance asks authors to list their deviations from a preregistration by hand (***Willroth and Atherton, 2024***).

Taken together, these findings suggest that the gaps follow less from careless authors than from describing a process in prose, where nothing marks a decision as missing and nothing keeps the copies of a decision in agreement. Studyflow gives each decision a place in one diagram, which makes a missing value easy to catch, and every audience reads a view of that one diagram (Results).

### Workflow engines

Studyflow can be read as a workflow modeling approach. Such approaches differ along three axes. An approach may define a process or execute it, may serve any domain or one (***Zhao et al., 2008***), and may model control flow or data flow (***Cuevas-Vicenttín et al., 2012***). Control-flow systems model what happens, and data-flow systems model which data are derived from which. A study needs both. It has a procedural flow of conditions, phases, and steps, and a data flow from raw to cleaned to analyzed data. A Studyflow diagram therefore carries both over one shared set of nodes, which few systems offer in one artifact.

Graphical platforms such as Galaxy (***The Galaxy Community, 2024***) and KNIME (***Berthold et al., 2009***) made analysis pipelines easier to compose. Modern engines, among them Nextflow (***Di Tommaso et al., 2017***), Snakemake (***Mölder et al., 2021***), Kedro (***Alam et al., 2026***), and Nipype and Pydra (***Jarecka et al., 2020***), model a process as a directed acyclic graph (DAG) and run it at scale. The Common Workflow Language (***Crusoe et al., 2022***) makes pipelines portable and declarative. In psychology, reproducible practice wraps the analysis in code, containers, and build tools (***Peikert and Brandmaier, 2021***), and continuous integration tools have been repurposed for analysis (***Beaulieu-Jones and Greene, 2017***).

Most of these tools are written for machines and developers. They model a workflow as a DAG with fixed inputs and require programming skills that ethics review panels, reviewers, and many collaborators do not have. A study, by contrast, is iterative and cyclic (***Ghosh et al., 2026***). Piloting revises the design, sessions repeat, and a preregistered sequential design can send a researcher back to collect more data (***Lakens, 2014***). Agentic AI frameworks met the same limit, because applications of language models need cycles, state, and human interrupts (***LangChain, 2024***). Studyflow keeps these loops in the study model, much as statecharts made the states of a complex system readable in one diagram (***Harel, 1987***), and hands each external computation to the toolkit built for it.

The machine learning community has described the failures of implicit coordination as “glue code” and “pipeline jungles”, in which changing anything changes everything (***Sculley et al., 2015***). Seven tool families evolved independently, namely build systems, CI/CD (the automated building and testing of software), data and machine learning orchestrators, scientific workflow systems, provenance standards, experiment trackers, and agent frameworks. All arrived at broadly the same primitives, which are typed steps, named data artifacts, directed graphs, and provenance. This convergence suggests that the primitives answer a general need rather than the habits of one community. Studyflow adopts these primitives and adds what none of these families expresses, the study itself. Its diagram states the between-subjects design, the assignment of participants, the consent step, and the preregistered hypotheses.

Two of Studyflow’s file conventions, a text form with one line per attribute and a diagram embedded in its exported image, have precedents outside research. Configuration as code is standard practice in CI/CD, yet a study of failing GitHub Actions workflows found YAML misconfigurations that often surface only when the workflow runs (***Zheng et al., 2026***). Studyflow keeps the YAML and adds a validating schema, which catches such errors before a run, and a visual view kept in step with the text. Embedding the source in an exported image makes it shareable between technical and non-technical audiences. Every image that a ComfyUI pipeline generates, for example, carries its full workflow, so sharing a reproducible pipeline amounts to sharing a picture (***ComfyUI contributors, 2023***).

### Experiment builders and orchestration platforms

A separate ecosystem specifies and runs the behavioral experiment itself. Libraries and builders such as PsychoPy (***Peirce et al., 2019***), jsPsych (***de Leeuw, 2015***), lab.js (***Henninger et al., 2022***), OpenSesame (***Mathôt et al., 2012***), and the online platform Gorilla (***Anwyl-Irvine et al., 2020***) implement tasks and studies. Orchestration platforms run whole online studies. Among them, oTree (***Chen et al., 2016***) and Empirica (***Almaatouq et al., 2021***) support interactive designs, Deliberate Lab runs real-time experiments with people and AI agents (***Qian et al., 2025***), Dallinger and PsyNet run complex automated timelines (***Harrison et al., 2020***), Pushkin serves very large online cohorts (***Hartshorne et al., 2019***), and the Experiment Factory deploys many cognitive tasks in containers (***Sochat, 2018***).

A design layer is also emerging. SweetPea compiles declarative factorial designs into stimulus sequences (***Musslick et al., 2022***), AutoRA closes the loop between design, data collection, and model discovery (***Musslick et al., 2024***), and SweetBean compiles one declarative stimulus specification into a jsPsych experiment for people or a text experiment for language models (***Strittmatter and Musslick, 2025***). Neuroscience has gone furthest toward machine-readable tasks. BEADL specifies the state machine of a single trial in validated XML (***Wulf, 2022***), and Bonsai (***Lopes et al., 2015***), pyControl (***Akam et al., 2022***), and Autopilot (***Saunders and Wehr, 2019***) drive the experimental apparatus from formal task descriptions.

Each of these tools specifies or runs one part of a study, such as a stimulus sequence, the state machine of a trial, or a deployment, in code or in a tool-specific builder. Several do so more expressively than Studyflow. Studyflow supplies the consent, eligibility, allocation, data format, and reporting around a task authored in one of them.

### Reporting guidelines and protocol registries

Experimental protocols are shared as free text, through registries such as protocols.io (***Teytelman et al., 2016***) or as supplements to manuscripts. The EQUATOR network (***Simera et al., 2010***) catalogs reporting guidelines, among them CONSORT for randomized trials (***Hopewell et al., 2025***), SPIRIT for protocols, first published in 2013 and updated in 2025 (***Chan et al., 2013***, ***2025***), CHART for evaluations of chatbots (***Huo et al., 2025***), STROBE (***von Elm et al., 2007***), STARD (***Bossuyt et al., 2015***), PRISMA (***Page et al., 2021***), and TIDieR (***Hoffmann et al., 2014***). Several of them standardize flow diagrams (***Egger et al., 2001***). These guidelines impose structure only when the study is reported. They store it in free-text fields and in document formats such as PDF or DOCX, and they give no representation of the procedure that a machine can run or check.

Executable publishing approaches the same problem from the publisher’s side. eLife’s Executable Research Articles make the analysis live and runnable inside the published paper (***Maciocci et al., 2019***; ***Tsang and Maciocci, 2020***), and hypothesis tests written as code make the statistical prediction checkable (***Lakens and DeBruine, 2021***). The experimental procedure that produced the data, however, remains in prose.

### Data standards and ontologies

Community standards such as BIDS (***Gorgolewski et al., 2016***) and its extensions (***Pernet et al., 2019***), Psych-DS (***Psych-DS Working Group, 2024***), CSVW (***Tennison and Kellogg, 2015***), and the Behaverse Data Model (***Behaverse Project, 2025***), together with the FAIR principles (***Wilkinson et al., 2016***), prescribe how datasets are organized. Related efforts structure analysis outputs and methods reporting, such as NIDM-Results (***Maumet et al., 2016***) and ARTEM-IS, from its design guidelines (***Styles et al., 2021***) to its reporting template for EEG methods (***Šoškić et al., 2025***). All of them make the data or their products machine-readable, but they say little about the process that produced the data. Studyflow describes that process and refers to these standards for the data themselves.

### Provenance and packaging

Another line of work pins the computational environment so that an analysis runs again identically. Package managers such as conda and pip, container images such as Docker and Singularity, and job managers that run each experiment in a container, such as Caliban (***Ritchie et al., 2020***), freeze software dependencies. They capture the environment in which the code runs, not the experimental procedure that produced the data. The W3C PROV standard defines a vocabulary for provenance, that is, where data came from and which process produced them (***Moreau and Missier, 2013***). RO-Crate packages research artifacts with their metadata for FAIR exchange and archiving (***Soiland-Reyes et al., 2022***), and Workflow Run RO-Crate records runs of computational workflows (***Leo et al., 2024***). Systems such as Science Capsule record which software produced which output (***Ghoshal et al., 2021***; ***Souza et al., 2022***), and process mining recovers process models from runtime traces (***van der Aalst, 2016***).

These approaches describe what was run after the fact. They track the computation but rarely the experimental context, such as eligibility decisions, randomization, manual annotations, protocol deviations, or the behavior of a participant (***Simmons et al., 2018***). Studyflow complements them. It is a specification written before the run, and these standards can package its runs.

### Visual notations

Box-and-arrow figures show the logic of a study at a glance, but they are often not standardized, rarely connected to code, and usually drawn for one audience, such as a CONSORT flow for a journal, a slide for a funding agency, or a sketch for an engineer (***Bogale et al., 2024***). Adjacent fields have standardized graphical notations, notably the Systems Biology Graphical Notation (***Le Novère et al., 2009***). Efforts to document and visualize workflows for communication and publication point in the same direction (***Willoughby and Frey, 2017***), yet no such notation targets experimental cognitive science.

BPMN (*Object Management Group, 2014*) itself has been used for clinical pathways and research workflows (*Braun et al., 2014*; *Dhond et al., 2021*; *Knight et al., 2024*; *Pufahl et al., 2022*; *Zarour et al., 2019*), serverless machine learning (*Tetzlaff, 2022*), collaboration between humans and agents (*Ait et al., 2026*), organizational modeling (*Guerreiro and Dietz, 2024*), and process simulation (*Cimino et al., 2025*). It has mature tools, such as bpmn-js (*Camunda Services GmbH and contributors, 2024*), and tools that generate executable workflow code from a drawn diagram (*Diagrid, 2025*). Recent authoring tools based on large language models, such as ProMoAI (*Kourani et al., 2024*) and conversational modeling (*Köpke and Safan, 2025*), speed up drafting, but fluent syntax alone does not supply semantics or validation (*Lauer et al., 2026*). Separating a drawn notation from a precisely defined semantics is also the route the OMG took in SysML v2, its recent standard for systems modeling, which pairs graphical and textual notations with a kernel language that has a formal semantics (*Object Management Group, 2025*).

Three findings bear on how readable BPMN diagrams are. In practice, BPMN models use a small part of the notation, on average nine kinds of element (***zur Muehlen and Recker, 2008***). Comprehension of a process model declines as the model grows (***Reijers and Mendling, 2011***), and an analysis of BPMN’s symbols against principles of notation design found several of them hard to tell apart (***Moody, 2009***; ***Genon et al., 2011***).

### Machine-readable protocols in other fields

The move toward machine-readable protocols is not unique to the cognitive and behavioral sciences. Clinical research is standardizing the protocol document itself, through CDISC ODM and its study design extension (***CDISC, 2023***), the ICH M11 structured digital protocol (***ICH, 2025***), and the AI extensions SPIRIT-AI and CONSORT-AI (***Cruz Rivera et al., 2020***; ***Liu et al., 2020***). In the wet lab, executable protocol languages such as Autoprotocol, LabOP, and Aquarium author and log bench procedures from one specification (***Bartley et al., 2023***; ***Vrana et al., 2021***). ISA-Tab structures experiment metadata for reuse (***Sansone et al., 2012***), and psychology is formalizing the analysis plan as machine-readable preregistration (***Peters, 2023***). None of these specifies an executable experiment in which the instrument may be as varied as a cognitive task and the participant may be a person or an artificial agent without a change to the protocol.

### Artificial agents and AI evaluation

The same gap has been identified within AI evaluation. Shared harnesses standardize how models are scored, among them HELM (***Liang et al., 2023***), the LM Evaluation Harness (***Biderman et al., 2024***), BIG-bench (***Srivastava et al., 2023***), and Inspect (***AI Security Institute, UK, 2024***), and new evaluation frameworks are converging on them from earlier task specifications (***METR, 2024***). Agentic benchmarks now ship whole executable environments (***Zhou et al., 2024***; ***Xie et al., 2024***; ***Mialon et al., 2024***). Yet audits repeatedly find that what was run cannot be recovered from what was reported. None of 400 surveyed AI papers documented everything needed to reproduce them (***Gundersen and Kjensmo, 2018***), and an independent attempt reproduced only about 64% of 255 machine learning papers (***Raff, 2019***). Results shift with undocumented details of the experiments (***Biderman et al., 2024***; ***Leech et al., 2024***), aggregate scores hide the behavior on single instances (***Burnell et al., 2023***), and widely used benchmarks fail basic criteria of reproducibility (***Reuel et al., 2024***; ***Kapoor et al., 2025***). These harnesses are specifications that only developers read and only machines run. None extends to a human cohort, to eligibility criteria, or to publication figures.

Research on machine behavior has called for studying intelligent machines with the methods of behavioral science (***Rahwan et al., 2019***). A fast-growing literature, gathered under the name of machine psychology (***Hagendorff et al., 2024***), now administers psychology experiments to language models. It includes batteries of cognitive tasks (***Binz and Schulz, 2023***; ***Coda-Forno et al., 2024***), simulated human samples (***Aher et al., 2023***; ***Argyle et al., 2023***), comparisons of humans and models on the same tasks (***Webb et al., 2023***; ***Strachan et al., 2024***; ***Mei et al., 2024***), and foundation models of cognition trained on human performance transcribed into text (***Binz et al., 2025***). In each case, the protocol is a custom prompting harness written anew for each paper, and the human and model administrations are matched by hand. Methodological critiques (***Ivanova, 2025***; ***Dillion et al., 2023***; ***Lin, 2025***), a consensus reporting checklist for studies of language models (***Feuerriegel et al., 2026***), and the CHART guideline for studies that evaluate chatbots (***Huo et al., 2025***) now call for a pinned, shareable, and executable record of how an experiment was administered. No current artifact provides such a record for a whole study. SweetBean, described above, provides it for the stimulus sequence.

The notation shows who decides what. A manual task is a step taken by a person, a language model only answers the messages that the study sends to its pool, and the decision of a gateway is a condition anyone can read. Agentic research systems draw this boundary in a separate figure (***Chen et al., 2026***), whereas in Studyflow it is part of the executable study model. They have also arrived at similar records from the other direction. Brain Researcher seals a commitment card with a content hash before an analysis runs, and afterwards writes a claim card that classifies each claim as one of six outcomes, such as accepted or rejected (***Chen et al., 2026***). A deposited Studyflow diagram plays the role of the commitment card, and its executed diagram the role of the claim card. The diagram differs in two ways. It is executable and can render the figure, and it spans the whole study lifecycle from consent to reporting.

For AI evaluation, a benchmark and its human baseline can become one auditable artifact. Rankings built on a single task are fragile (***Dehghani et al., 2021***), and psychometric evaluation calls for a battery of tasks varied in a controlled way (***Wang et al., 2026***; ***Bean et al., 2025***), whereas agentic benchmarks typically collect their human baselines outside the process that the experimental design defines (***Mialon et al., 2024***). A diagram would then sit beside model cards, evaluation cards, and datasheets (***Mitchell et al., 2019***; ***Dhar et al., 2025***; ***Gebru et al., 2021***) as an evaluation card that a third party can run as well as read, as independent audits require (***Raji et al., 2022***). The checklists proposed for studies of language models and for AI benchmarks (***Feuerriegel et al., 2026***; ***Reuel et al., 2024***; ***Zhu et al., 2025***) add items on the model, the prompts, and the settings (***Huo et al., 2025***), which one diagram would carry for human and artificial cohorts alike.

### Summary

Each body of work covers part of a study. Workflow engines run analyses, experiment builders and orchestration platforms run tasks and sessions, reporting guidelines and data standards describe the report and the data, provenance standards record what was run, and visual notations draw processes for people to read. Evaluation harnesses do the same for artificial agents, without a human cohort. None of them holds the whole study, from eligibility and allocation through the analysis to the published figure, as one artifact that people can read and machines can run, for human and artificial participants alike. Studyflow is designed to fill that gap, and it calls the tools reviewed here rather than replacing them.

Appendix 1—table 1 pairs each documented problem with the principle it implies and with the part of this paper that examines it.

**Appendix 1—table 1.**
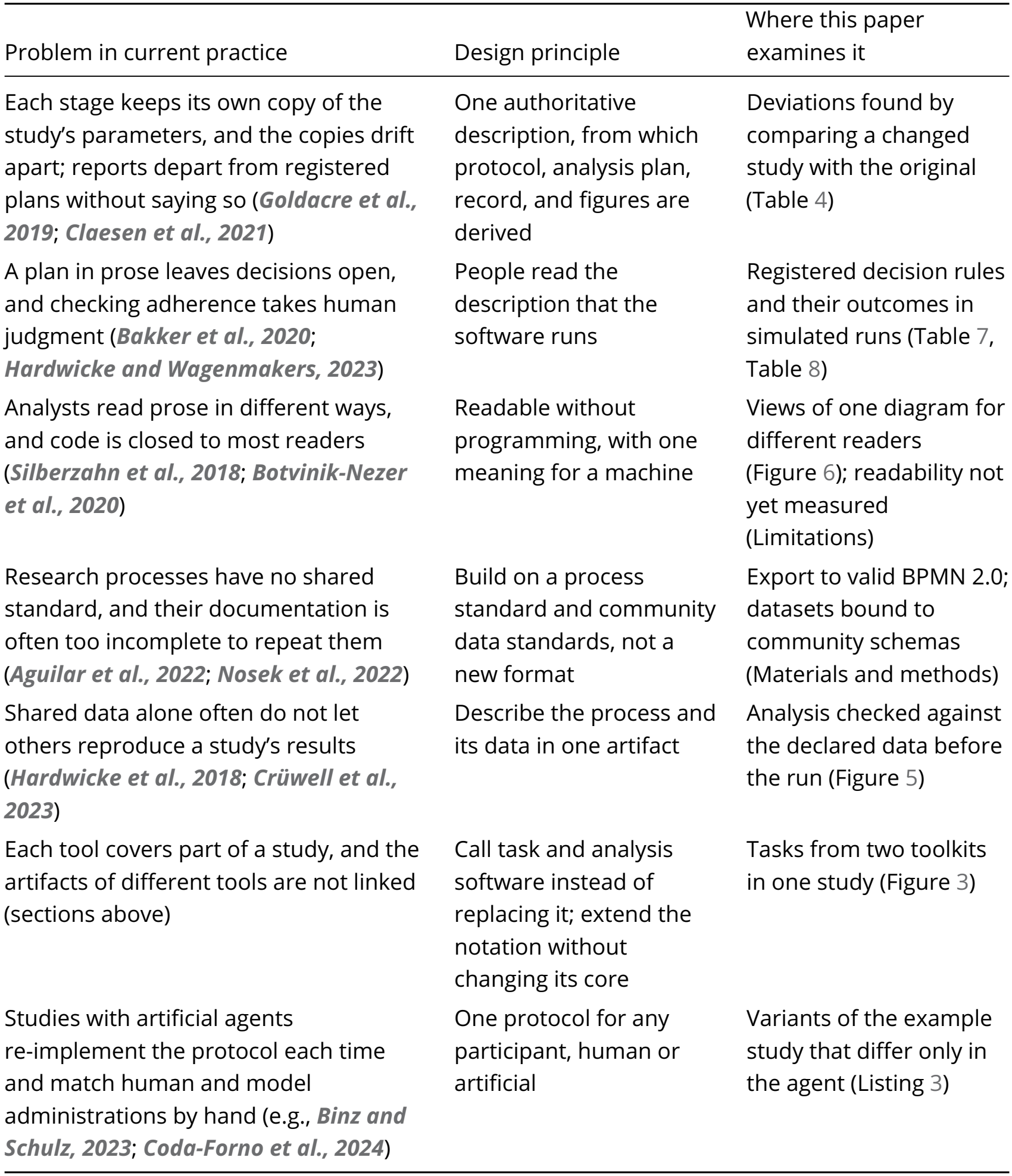
. **Problems in current practice reported in the literature (sections above), the principle each implies for the design of a study description, and the part of this paper that examines it.**

| Problem in current practice | Design principle | Where this paper examines it |
|---|---|---|
| Each stage keeps its own copy of the study’s parameters, and the copies drift apart; reports depart from registered plans without saying so (***Goldacre et al., 2019***; ***Claesen et al., 2021***) | One authoritative description, from which protocol, analysis plan, record, and figures are derived | Deviations found by comparing a changed study with the original (Table 4) |
| A plan in prose leaves decisions open, and checking adherence takes human judgment (***Bakker et al., 2020***; ***Hardwicke and Wagenmakers, 2023***) | People read the description that the software runs | Registered decision rules and their outcomes in simulated runs (Table 7, Table 8) |
| Analysts read prose in different ways, and code is closed to most readers (***Silberzahn et al., 2018***; ***Botvinik-Nezer et al., 2020***) | Readable without programming, with one meaning for a machine | Views of one diagram for different readers (Figure 6); readability not yet measured (Limitations) |
| Research processes have no shared standard, and their documentation is often too incomplete to repeat them (***Aguilar et al., 2022***; ***Nosek et al., 2022***) | Build on a process standard and community data standards, not a new format | Export to valid BPMN 2.0; datasets bound to community schemas (Materials and methods) |
| Shared data alone often do not let others reproduce a study’s results (***Hardwicke et al., 2018***; ***Crüwell et al., 2023***) | Describe the process and its data in one artifact | Analysis checked against the declared data before the run (Figure 5) |
| Each tool covers part of a study, and the artifacts of different tools are not linked (sections above) | Call task and analysis software instead of replacing it; extend the notation without changing its core | Tasks from two toolkits in one study (Figure 3) |
| Studies with artificial agents re-implement the protocol each time and match human and model administrations by hand (e.g., ***Binz and Schulz, 2023***; ***Coda-Forno et al., 2024***) | One protocol for any participant, human or artificial | Variants of the example study that differ only in the agent (Listing 3) |

## Appendix 2. Glossary

**Appendix 2—table 1.**
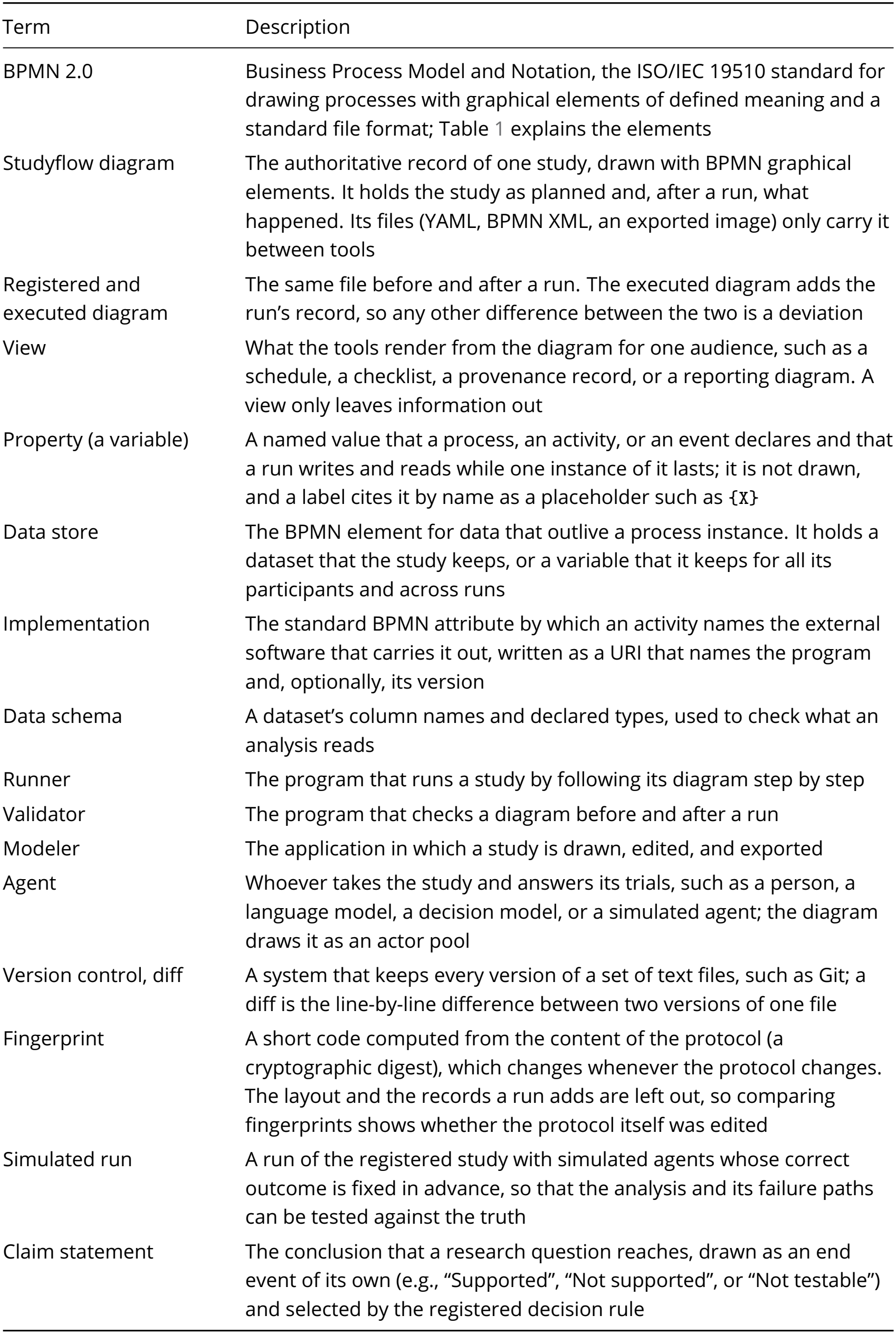
. **Technical terms used in this paper.**

| Term | Description |
|---|---|
| BPMN 2.0 | Business Process Model and Notation, the ISO/IEC 19510 standard for drawing processes with graphical elements of defined meaning and a standard file format; Table 1 explains the elements |
| Studyflow diagram | The authoritative record of one study, drawn with BPMN graphical elements. It holds the study as planned and, after a run, what happened. Its files (YAML, BPMN XML, an exported image) only carry it between tools |
| Registered and executed diagram | The same file before and after a run. The executed diagram adds the run’s record, so any other difference between the two is a deviation |
| View | What the tools render from the diagram for one audience, such as a schedule, a checklist, a provenance record, or a reporting diagram. A view only leaves information out |
| Property (a variable) | A named value that a process, an activity, or an event declares and that a run writes and reads while one instance of it lasts; it is not drawn, and a label cites it by name as a placeholder such as {X} |
| Data store | The BPMN element for data that outlive a process instance. It holds a dataset that the study keeps, or a variable that it keeps for all its participants and across runs |
| Implementation | The standard BPMN attribute by which an activity names the external software that carries it out, written as a URI that names the program and, optionally, its version |
| Data schema | A dataset’s column names and declared types, used to check what an analysis reads |
| Runner | The program that runs a study by following its diagram step by step |
| Validator | The program that checks a diagram before and after a run |
| Modeler | The application in which a study is drawn, edited, and exported |
| Agent | Whoever takes the study and answers its trials, such as a person, a language model, a decision model, or a simulated agent; the diagram draws it as an actor pool |
| Version control, diff | A system that keeps every version of a set of text files, such as Git; a diff is the line-by-line difference between two versions of one file |
| Fingerprint | A short code computed from the content of the protocol (a cryptographic digest), which changes whenever the protocol changes. The layout and the records a run adds are left out, so comparing fingerprints shows whether the protocol itself was edited |
| Simulated run | A run of the registered study with simulated agents whose correct outcome is fixed in advance, so that the analysis and its failure paths can be tested against the truth |
| Claim statement | The conclusion that a research question reaches, drawn as an end event of its own (e.g., “Supported”, “Not supported”, or “Not testable”) and selected by the registered decision rule |

## Appendix 3. Code excerpts of the example study

The excerpts below show, one stage at a time, how the elements that the Results describe are written in the Studyflow file. The complete diagrams and run records are in the supplementary repository (see Data availability).

### Design: enrollment and allocation

**Listing 1.** The Stage 1 excerpt of the diagram as text, abridged. It includes the start event with its reference to the consent document, the eligibility gateway with its inclusion criterion and the executable condition of its ‘yes’ path, and the allocation gateway with its allocation algorithm and ratio. The other path of each gateway (to ‘Excluded’ and to the control group) is its default path, which the diagram draws with a short slash across its start; it is not shown.

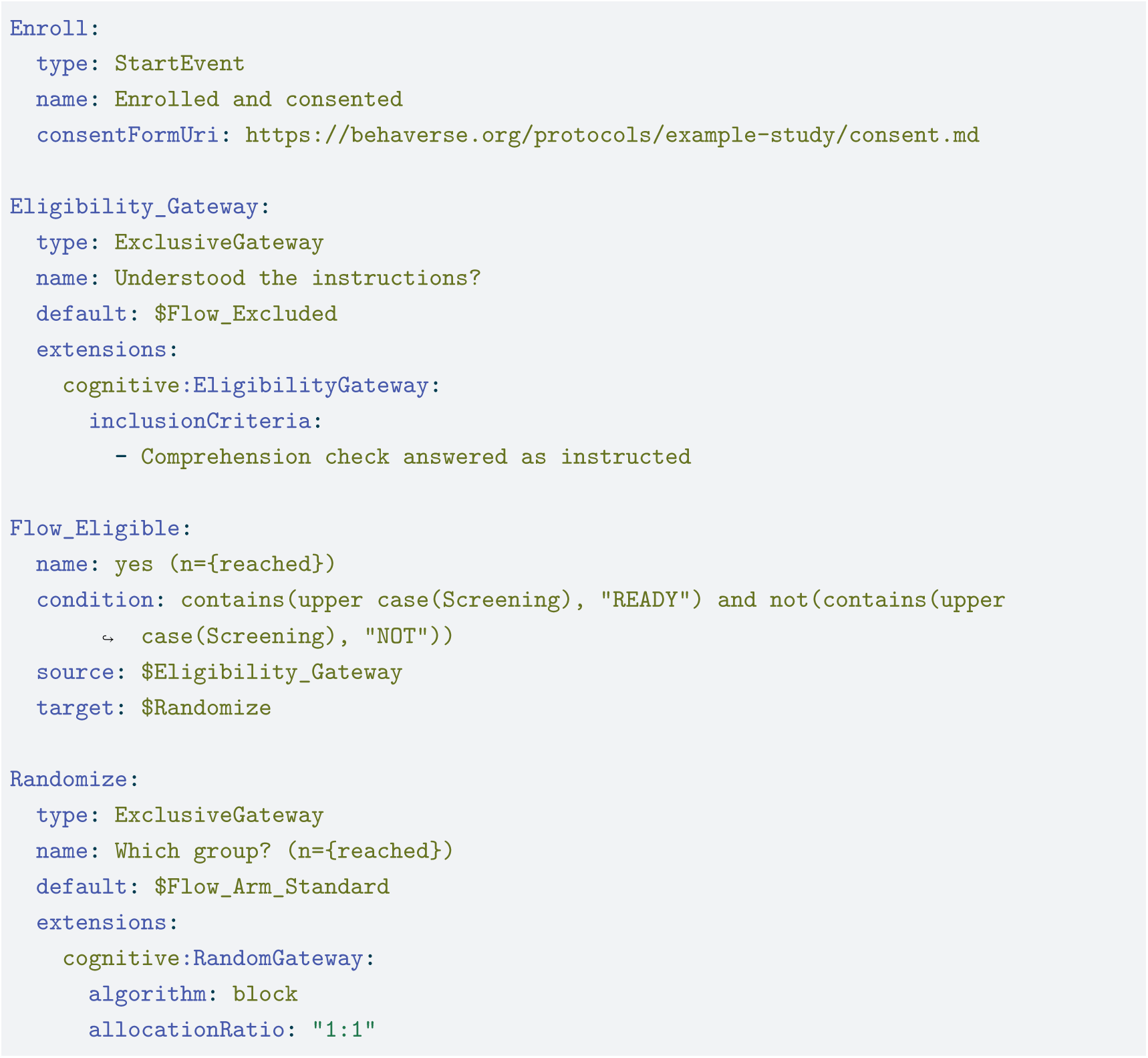

### Run: tasks and trial exchanges

**Listing 2.** The Stage 2 excerpt of the diagram as text, abridged. It includes the prompt with the strategy instruction and the two tasks of session 1 of the treatment group, each with the software and the agent that it names and the dataset that it writes its trials to. It ends with the session’s exit rule.

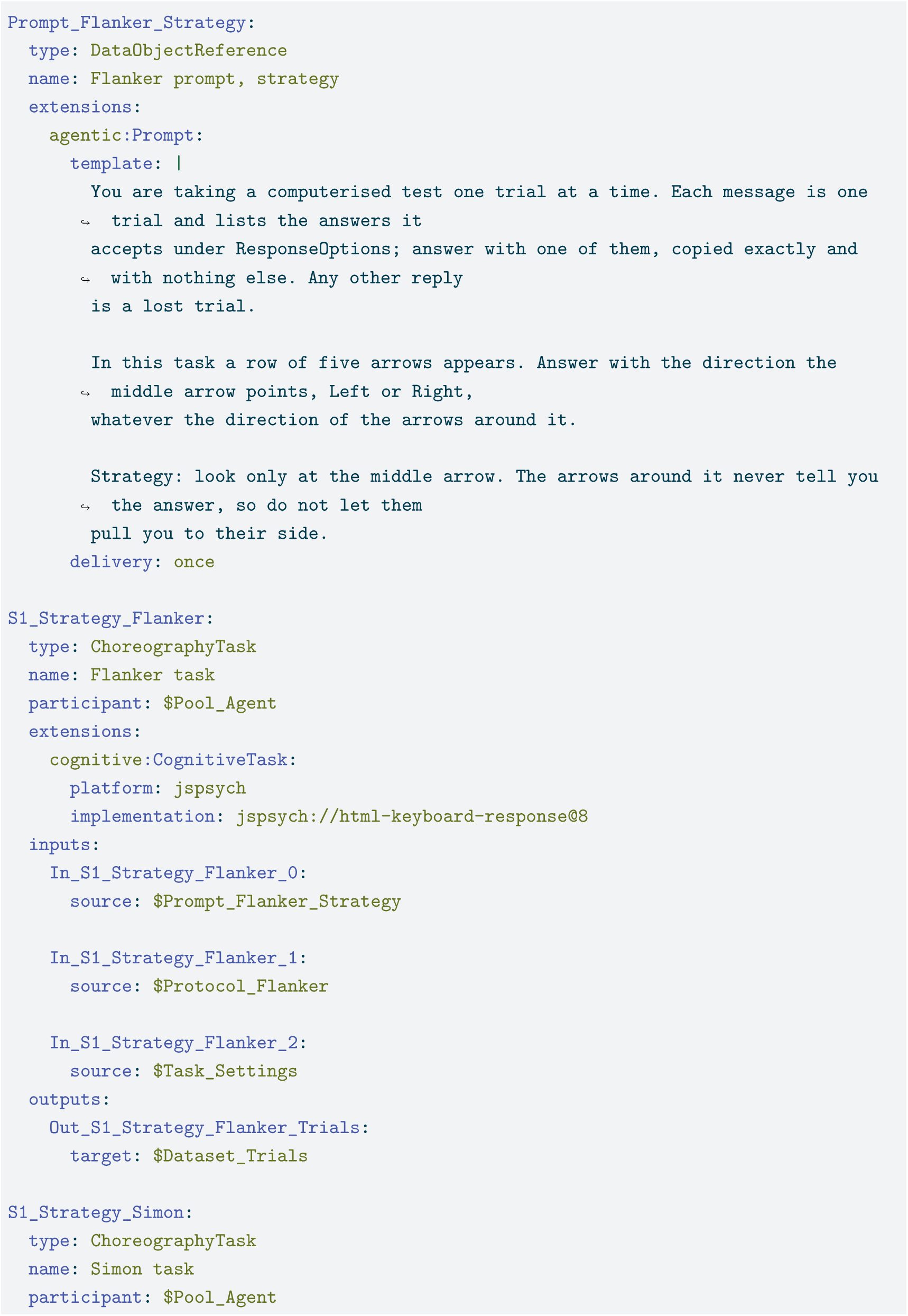
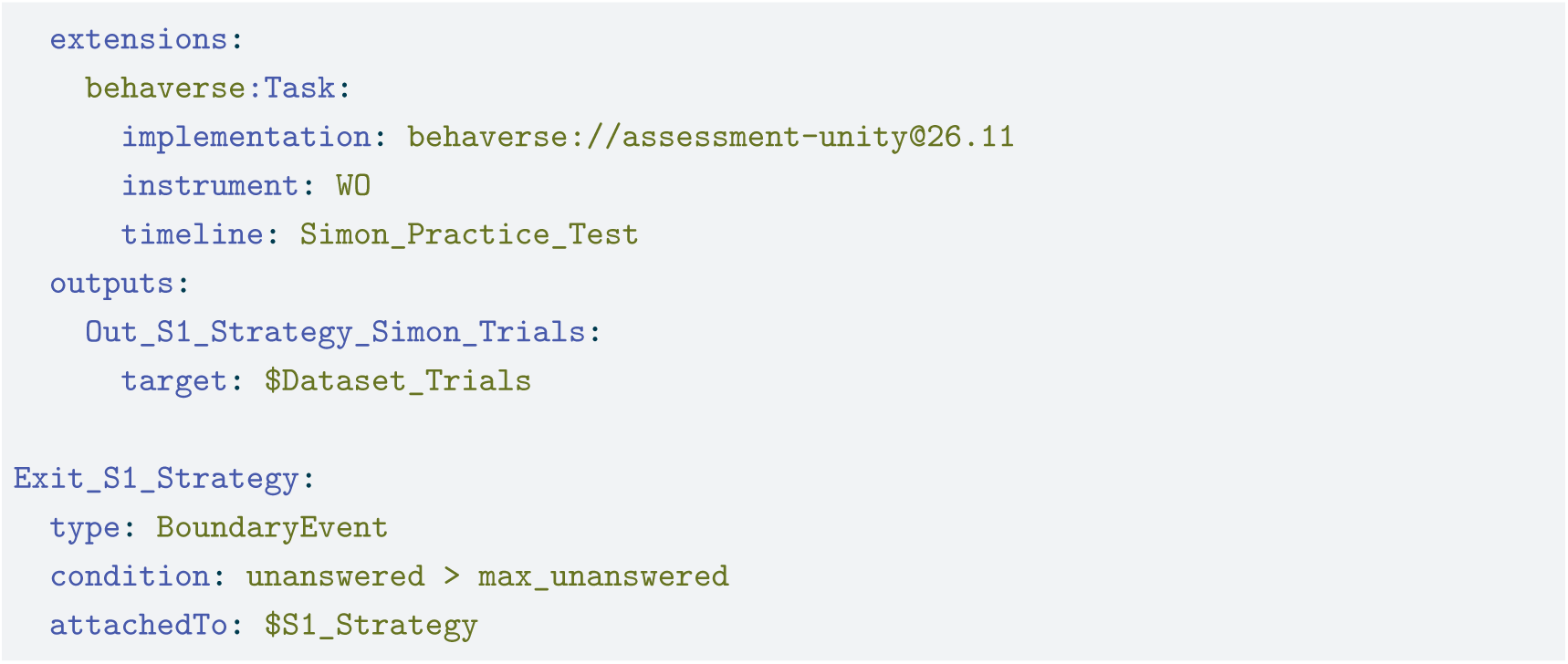

### Run: changing the agent

**Listing 3.** Who takes the study is stated in one place, the agent’s pool. The variant for Gemma 4 E4B differs from the example study (Gemma 4 E2B) only in the two lines shown, the pool’s name and the model it names. In this diff, lines that start with a minus sign appear only in the example study, and lines that start with a plus sign only in the variant. The variant for d1 3B changes the same two lines, and the simulated variant replaces the model with the response probabilities of the simulated agent (not shown).

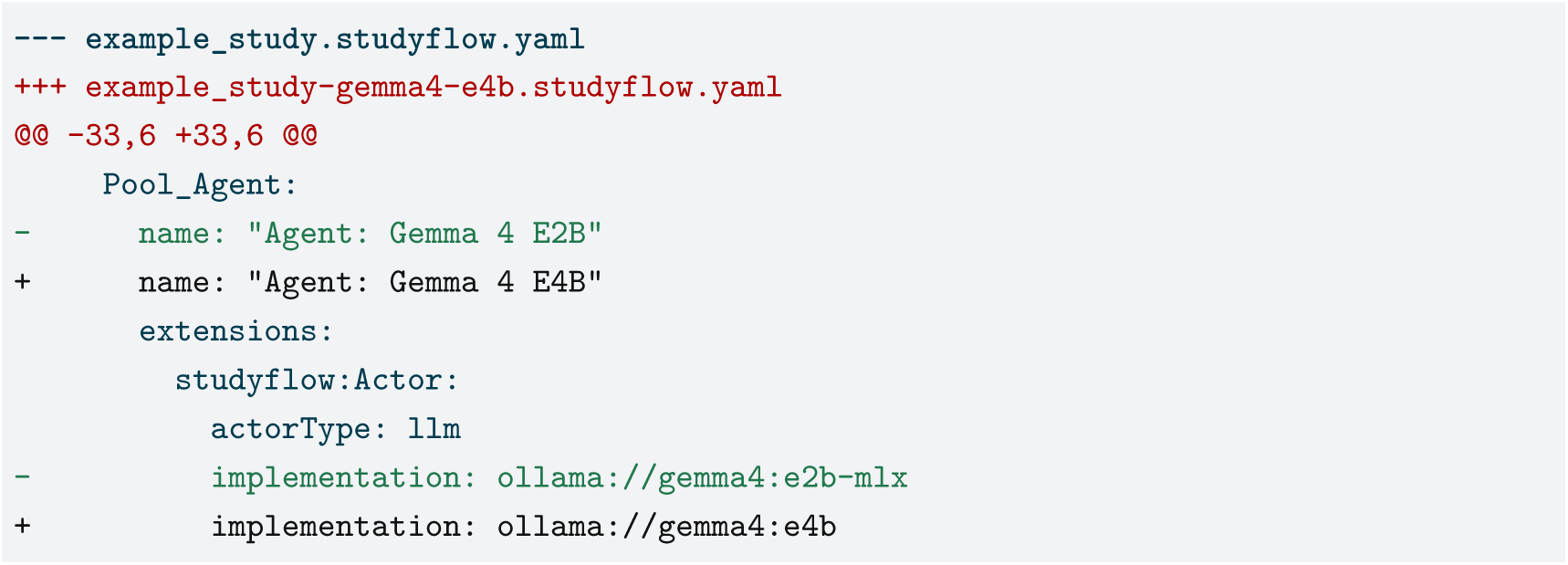

### Analyze: the registered rule

**Listing 4.** The Stage 3 excerpt of the diagram as text, abridged. It includes the decision rules, the t-test, which calls one library function with its arguments, and the ‘yes’ path of the decision gateway, whose condition reads the result of the t-test and the alpha of the decision rules.

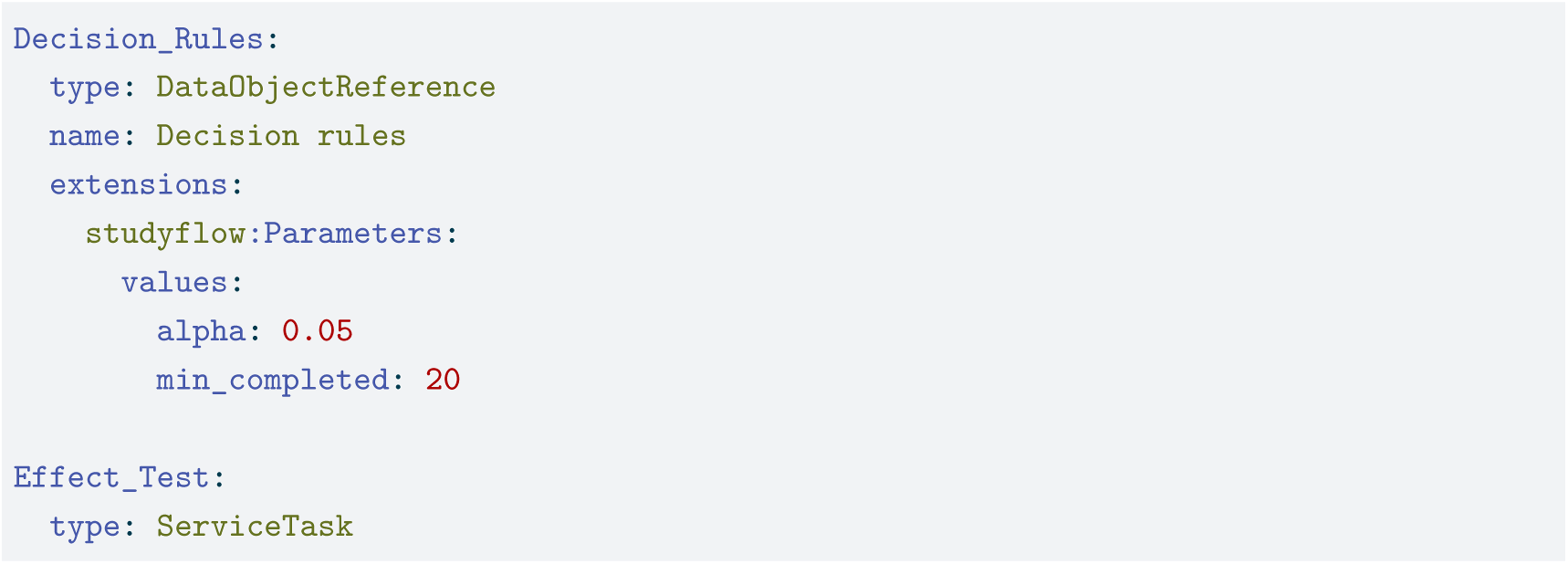
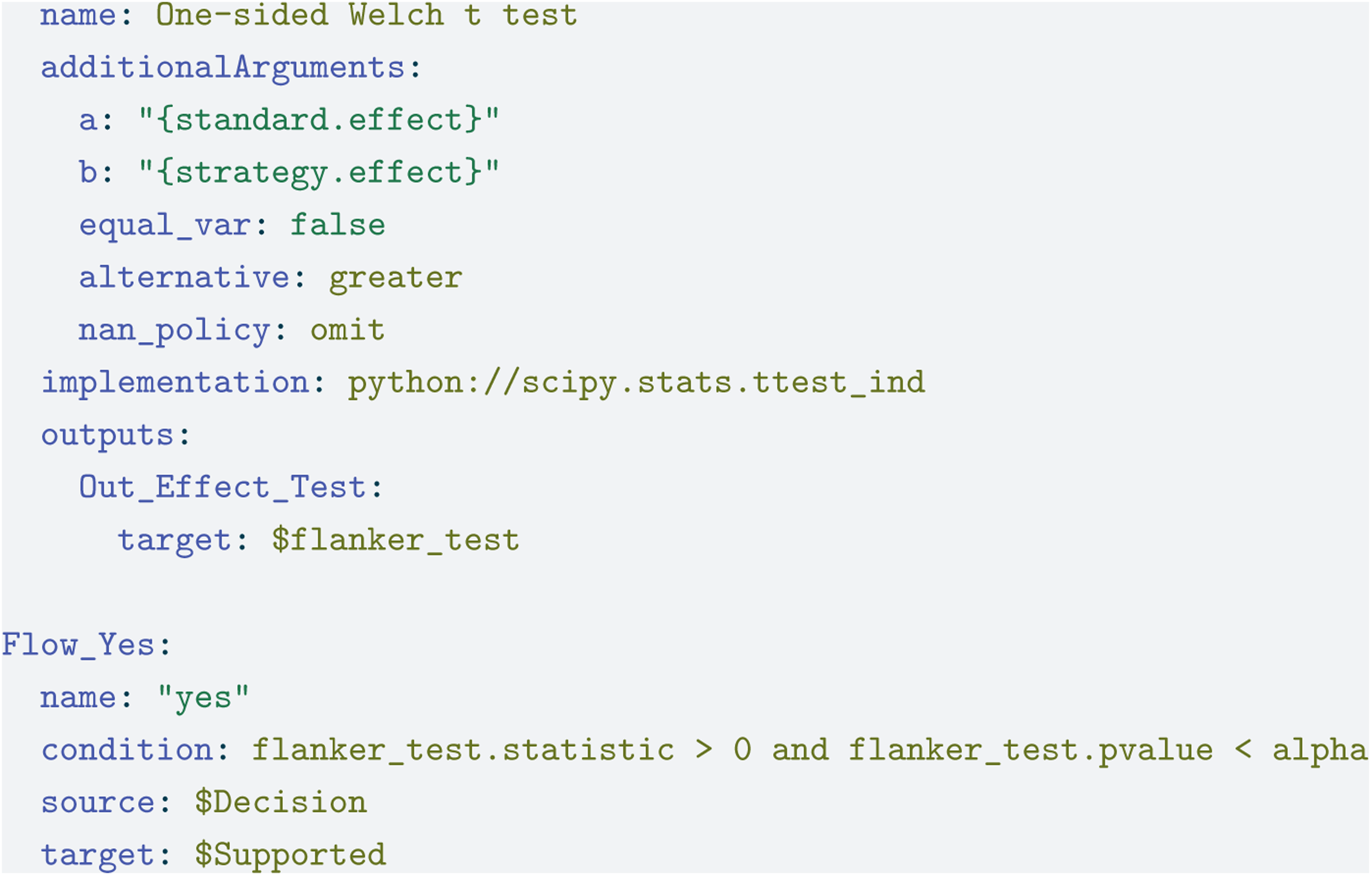

### Report: comparing the plan and the run

**Listing 5.** The registered and the executed diagram compared line by line (excerpt, with the run’s records abridged and the fingerprint, the commit, and the numbers shortened). The file is that of the simulated run with an effect built into the treatment group (Table 8). Every changed line, marked with a plus sign, was added by the run. These lines hold the run’s record with the protocol’s fingerprint, a note on each element the run reached, the counts, including the claim statement reached, and the computed values. No line of the protocol changed, so there is no deviation, and the validator confirms this by recomputing the fingerprint.

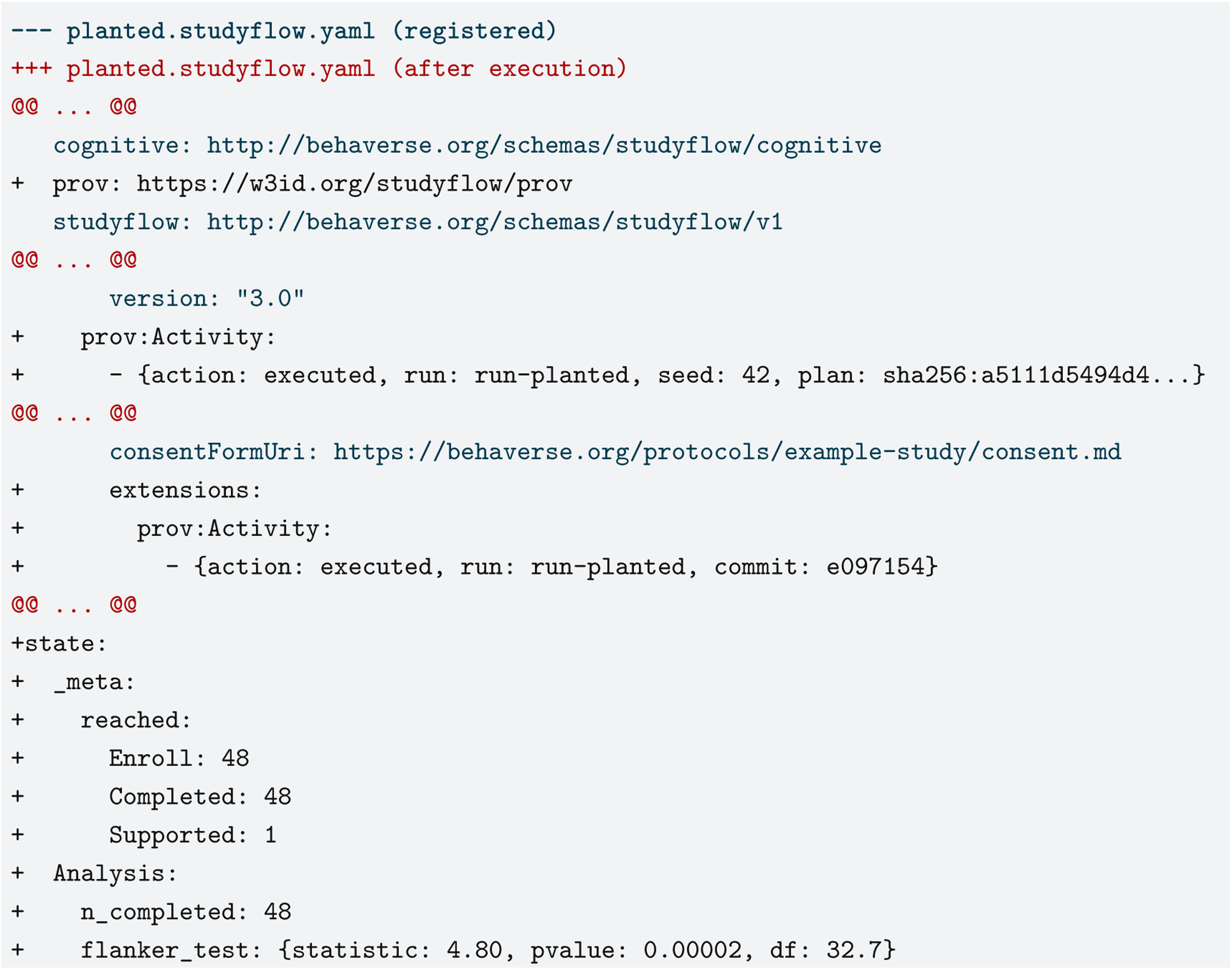

## Notes

### Competing Interest Statement

The authors have declared no competing interest.

